# Copper center parameterization of particulate methane monooxygenase reveals plasticity in Cu_D_ coordination

**DOI:** 10.64898/2026.12.14.773990

**Authors:** Joshua W. Peterson, Jinchan Liu, Ryan Carlsen, Pooja Dhileepkumar Rao, Victor S Batista, Jessica MJ Swanson

## Abstract

Particulate methane monooxygenase (pMMO) is a membrane-bound, copper-dependent metalloenzyme that catalyzes the selective oxidation of methane to methanol under ambient conditions by activating one of nature’s strongest C–H bonds. Recent high-resolution cryogenic electron microscopy (cryo-EM) structures of *Methylococcus capsulatus* (Bath) pMMO have resolved distinct copper coordination environments, providing a structural foundation for investigating their dynamics and functional roles. Here, using the cryo-EM structure as our experimental reference, we develop CHARMM36-compatible bonded force field parameters for three copper sites in pMMO: bis-His, Cu_B_, and Cu_D_. Partial charges and bonded parameters were optimized against quantum-mechanical (QM) calculations using the Force Field Toolkit (ffTK). A water distance matching approach was developed to refine copper Lennard-Jones parameters against QM/molecular mechanical (QM/MM) Cu–water interactions. The resulting models reproduce experimentally resolved and/or QM/MM coordination geometries and remain stable in atomistic simulations of membrane-embedded pMMO. At the proposed Cu_D_ active site, the isolated first-shell ligands favor a coordination geometry distinct from the cryo-EM structure, whereas the surrounding protein and hydration environment stabilize the experimentally observed state. Simulations allowing greater Cu_D_ flexibility sample both geometries. The first-shell preferred state remains stable upon QM/MM optimization and resembles a coordination state observed in the pMMO homologue ammonia monooxygenase. The resulting parameters provide a foundation for connecting the coordination, hydration, and conformational plasticity of pMMO copper sites with the protein-membrane dynamics that support methane oxidation.

**Statement of Significance:** pMMO is a membrane-bound enzyme that facilitates the oxidation of methane to methanol at ambient temperatures and pressures. Significant questions about the structure and dynamics of pMMO remain outstanding. This study presents molecular dynamic parameters for the copper ions bound within pMMO, enabling atomistic simulations of the dynamics of pMMO. We highlight a novel water-matching method for estimating Lennard-Jones parameters. Additionally, we explore potential plasticity in the enzyme’s active site, Cu_D_, where two conformations were observed in simulations. One resembles the cryo-EM conformation, while the other aligns with the geometries of the first-shell optimized ligands and resembles a coordination state observed in homologous ammonia monooxygenase.

## Introduction

Aerobic methanotrophs consume methane as their sole source of carbon and energy, providing an important biological sink for a potent greenhouse gas. Their metabolic process begins with the chemically demanding activation of one of nature’s strongest C–H bonds during the oxidation of methane to methanol.(1) Two enzymes are capable of performing this activation: particulate methane monooxygenase (pMMO), a membrane-embedded enzyme with three or four copper-binding sites, and soluble methane monooxygenase (sMMO), a cytosolic enzyme with a diiron active site.(2–6) Of the two, pMMO has a lower K_m_ value and is preferentially expressed when copper is available.(7) Its superior whole-cell affinity may derive in part from the membrane environment concentrating and co-localizing methane. However, how the membrane scaffold influences the methane oxidation mechanism, and what roles the different copper sites play, remain largely unknown.

Structural studies have provided the clearest insight into how pMMO’s distinct copper centers may contribute to methane oxidation. Initial crystal structures of inactive, detergent-solubilized pMMO identified three mononuclear copper-binding sites: bis-His, Cu_B_, and Cu_C_. However, these crystal structures did not resolve a region of highly conserved residues adjacent to the Cu_C_ site. Cryogenic electron microscopy (cryo-EM) of pMMO reconstituted into lipid nanodiscs, which partially restored activity, resolved this previously disordered region and revealed copper occupancy at Cu_D_ with Cu_C_ empty, while retaining copper at the bis-His and Cu_B_ sites (Fig. 1).(2) These experimental structures, in combination with improvements from quantum refinement, provide an increasingly detailed picture of the distinct coordination environments of the copper centers in native pMMO.(3,8,9) The copper sites differ substantially in coordination geometry, oxidation state, and proposed function. The role of the bis-His site remains unclear since it is weakly conserved across species and frequently found empty, while Cu_B_ is more strongly conserved and has been implicated in electron transfer.(6,10,11) Cu_C_ and Cu_D_ both have strictly conserved coordinating residues that form distinct coordination environments only ∼5.7 Å apart.(12) However, simultaneous Cu_C_/Cu_D_ occupancy has not been observed in pMMO structures, and Cu_D_ is preferentially occupied under native-like conditions. Although Cu_D_ occupancy alone does not guarantee activity, it has been proposed as the most likely site of methane oxidation, while the significance of Cu_C_ remains unknown. Why Cu_D_ is selectively occupied in active preparations of pMMO and how its coordination environment would enable methane activation also remains unresolved.

**Figure 1.**
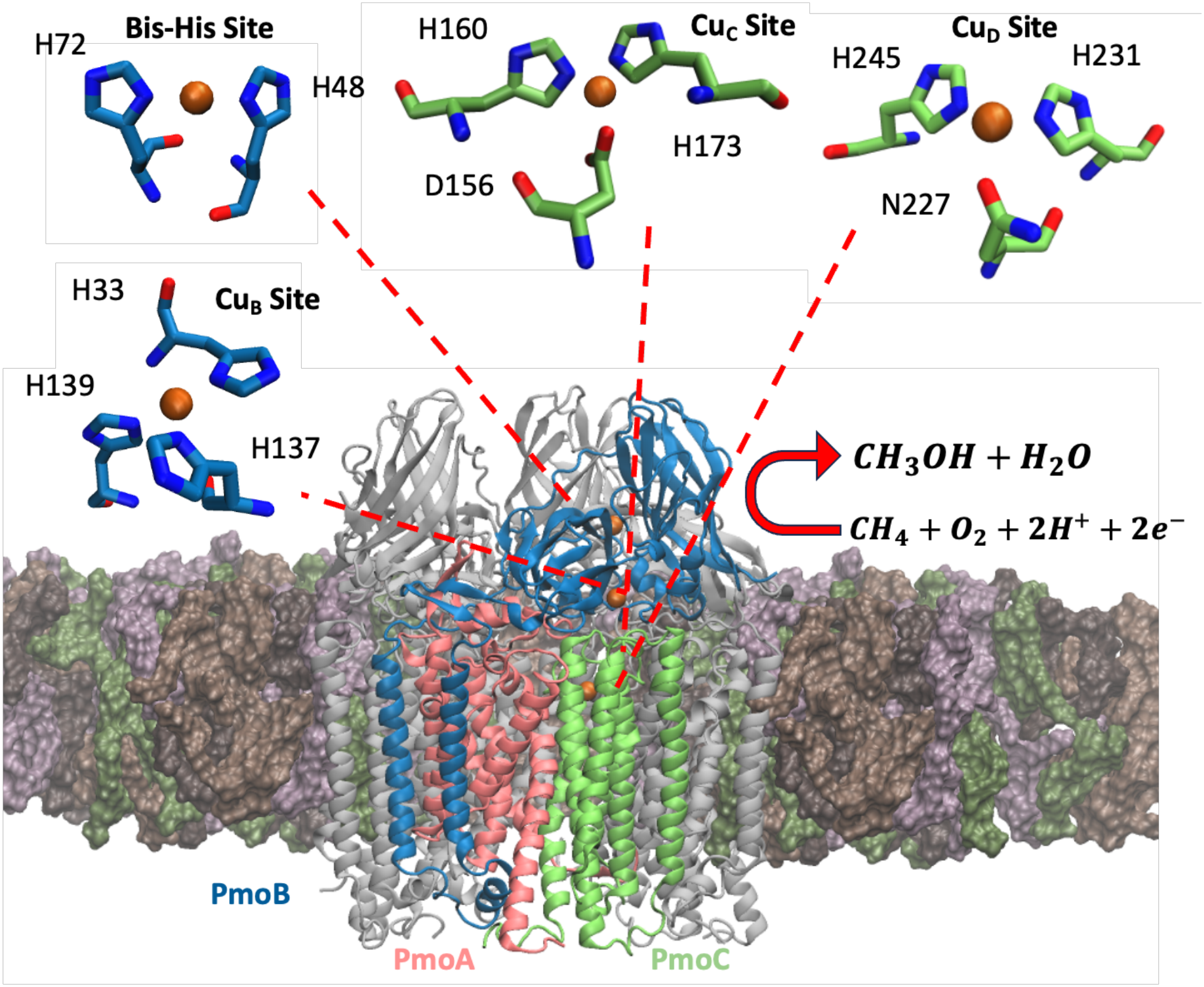
Membrane bound pMMO with bis-His, Cu_B_, Cu_C_, and Cu_D_ copper sites highlighted.

The selective occupation of Cu_D_ is particularly intriguing because Cu_D_ exhibits an unusual ligand coordination environment for copper. In the resting structure, Cu(I) is coordinated by two histidines and an asparagine side-chain carbonyl oxygen, with a fourth labile water ligand. The neighboring Cu_C_ site retains the two histidine ligands but substitutes an aspartate carboxylate for the asparagine carbonyl of Cu_D_. Asparagine coordination of copper is rare, suggesting that this ligand may play a unique role in tuning Cu_D_ electronic structure for methane oxidation. The other occupied copper sites are strikingly different: bis-His has an approximately linear Cu(I) center, whereas Cu_B_ contains a three histidine pseudo-octahedral Cu(II) center. Thus, within a single pMMO protomer, the protein binds copper using markedly different combinations of ligand identity, coordination geometry, and oxidation state.

This diversity is consistent with broader observations of copper-dependent monooxygenases: there is no single copper coordination geometry required for this class of enzymes. Instead, different protein scaffolds have evolved to work with substrates with strikingly different size, shape, and chemical composition. Lytic polysaccharide monooxygenases (LPMOs) use a single histidine-brace copper center to oxidize extended carbohydrate substrates, whereas peptidylglycine α-hydroxylating monooxygenase (PHM) and dopamine β-monooxygenase (DβM) contain two spatially separated copper sites to hydroxylate peptide and catecholamine substrates, respectively. (13–15) Ammonia monooxygenase (AMO) provides the closest comparison to pMMO because it shares the same overall architecture while oxidizing the more polar substrate ammonia. Recent AMO structures reveal simultaneous occupancy of sites corresponding to Cu_C_ and Cu_D_, accompanied by local rearrangement and lipid insertion between the copper coordinating residues.(16) However, the functional relevance of the lipid is unclear since AMO lacked significant ammonia oxidation activity in these preparations. Together, this family of enzymes suggests that catalytic competence does not depend on one universally optimal copper geometry. Instead, the surrounding protein uniquely positions the substrate relative to copper while controlling copper coordination, solvent access, and the structural rearrangements required for substrate activation and oxidation. Defining how individual coordination environments access and stabilize different reactive states may therefore reveal broader structure–mechanism relationships underlying the diversity of copper-dependent monooxygenation reactions. Exploring conformational plasticity in pMMO’s copper sites may assist in improving our understanding of these relationships.

While high-resolution cryo-EM and quantum-refined structures provide essential snapshots of these copper coordination environments, identifying such structure-mechanism relationships requires understanding their dynamic behavior. This is particularly important for determining how copper coordination responds to substrate and reductant association, hydration, and changes in the surrounding membrane environment, including lipid composition, membrane curvature, and even transmembrane voltage. All-atom molecular dynamics (MD) simulations provide a means of sampling these coupled protein, membrane, solvent, and metal-site motions, but require force-field parameters capable of reproducing each copper coordination environment without artificially suppressing its structural flexibility. This presents a particular challenge for transition-metal centers (17) where metal–ligand interactions are strongly dependent on oxidation state, coordination number, ligand identity, and local geometry. Because the occupied bis-His, Cu_B_, and Cu_D_ sites differ in each of these properties, capturing their dynamics requires site-specific parameterization.

Here, we develop CHARMM36-compatible bonded models for the three cryo-EM occupied copper sites (bis-His, Cu_B_, and Cu_D_) starting from the cryo-EM pdb structure of the resting-state pMMO from *Methylococcus capsulatus* (Bath).(2) Site-specific partial charges and bonded parameters were derived from quantum-mechanical (QM) calculations and validated against cryo-EM and QM/MM structures through atomistic simulations of membrane-embedded pMMO. Because conventional LJ parameterization produced structural artifacts for the flexible, low-coordinate copper sites (bis-His and Cu_D_), we developed a Cu–water distance matching strategy that incorporates interactions within the local protein environment. The resulting parameter sets reproduce the three experimentally resolved coordination structures while also revealing an alternative coordination geometry in the Cu_D_ site favored by the isolated first-shell ligands. This first-shell preferred geometry is energetically stable in QM/MM and is optionally sampled in simulations up to ∼45% of the time in one of the developed parameter sets. Collectively, this work provides site-specific classical models for the distinct pMMO copper sites and a framework for developing them, while revealing potential conformational plasticity at the Cu_D_ site that may play a role in the oxidation mechanism.

## Methods

We used the cryo-EM structure of *M. capsulatus* (Bath) pMMO (PDB 7S4H) as the structural basis for parameterization of the three occupied copper sites: bis-His, Cu_B_, and Cu_D_. Three general approaches are commonly used to represent metal centers in classical MD: bonded models, which explicitly describe metal–ligand bonds, angles, and dihedrals; nonbonded models, which represent coordination through electrostatic and Lennard-Jones (LJ) interactions; and cationic dummy-atom models, which distribute charge around the metal center to approximate its electronic structure. To enable simulations of the experimentally resolved resting-state copper sites, we selected a bonded representation that preserves their established metal–ligand connectivity while allowing fluctuations within each individual coordination environment. CHARMM36-compatible bonded models were constructed using ffTK,(18) a visual molecular dynamics (VMD) plugin.(19) Parameters for the CHARMM36 potential energy function were developed independently for each copper site, including partial atomic charges (*q*); LJ parameters (ε and r_min_) for the copper ions; force constants for bonds (*k_b_*), angles (*k_θ_*), proper dihedrals (*k_Φ_,_n_)* and improper dihedrals (*k_φ_*); equilibrium values for bonds (*b_0_*), angles (*θ_0_*), and improper dihedrals (*φ_0_*); and phase shifts (*δ*) and multiplicity (n) for proper dihedrals. (20):

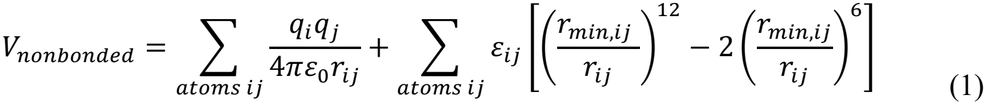

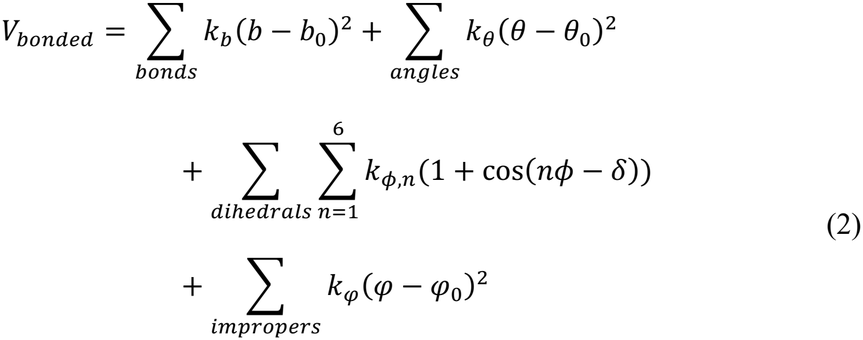

where ε_0_ is the vacuum permittivity, r_ij_ is the distance between atoms i and j, b is the distance between atoms in a bond, θ is the angle between 3 atoms, Φ is the measure of the dihedral angle, and φ is the measure of the improper dihedral angle. Existing bond, angle, and dihedral terms within the coordinating ligands were taken by analogy from CHARMM36 parameters. QM/MM optimized geometries of the membrane-embedded protein plus QM optimized geometries and Hessians of the copper-site clusters were used to develop non-bonded and bonded parameters, as detailed below.

### System preparation

The 7S4H pdb structure was prepared for parameterization by initially building in missing residue loops in PmoA and PmoC subunits using MODELLER(21) and evaluating protonation states with PROPKA,(22) combined with visual hydrogen-bond analysis of Asp, Glu, and His residues to factor in hydrogen-bonding networks and salt bridge interactions (details in SI system setup). The protein was then hydrated internally using DOWSER++(23) while retaining cryo-EM resolved waters. Since DOWSER++ tends to overhydrate protein transmembrane domains, waters placed in the transmembrane region adjacent to lipids were manually removed. A total of 186 internal water molecules were added. CHARMM-GUI was then used to build the surrounding membrane lipids and solvate externally with a 0.250 M NaCl-water solution, consistent with the cryo-EM buffers.(2,24) The membrane composition is a model native lipid bilayer based on whole-cell lipidomics results from *M. Capsulatus* (Bath) containing POPE (33%), CDL (16%), DPPE (22%), POPG (14%), POPC (5%), and DPPG (10%) (details in SI system setup). The final box dimensions were 160 Å x 160 Å x 168 Å with 437k atoms.

### QM/MM optimizations, QM calculations, and parameterization sites

The three copper ions in pMMO are ∼20 Å apart. Thus, 15 Å spheres around each copper site were used for initial QM/MM optimizations.(25) All QM/MM calculations were performed using the ONIOM method(26) as implemented in Gaussian16.(27) Atoms 12-15 Å from Cu in the MM region were frozen at the cryo-EM coordinates. The QM regions are defined as follows: bis-His site (Cu, His 48, and His 72); Cu_B_ site (Cu, His 33, His 137, and His 139); Cu_D_ site (Cu, His 231, His 245, and Asn 227). The MPW1K DFT level of theory was used for QM layers and QM-only calculations,(28) using the cc-pVTZ(29) basis set on Cu and the 6-31G(d,p)(30–32) basis set for all other atoms. Single-point energies use the same level of theory with the aug-cc-pVTZ basis set on all atoms. Default convergence criteria were used for geometry optimizations. The MPW1K functional was selected due to its ability to reproduce Cu-water binding energies in small copper-water clusters.(33) The reproducibility of optimized geometries and parameters was confirmed using the M11-L(34) level of theory with the same basis sets. All QM calculations were performed using Gaussian16.(27) The MM layer was calculated using the CHARMM36 force field. Structure visualization was done using GaussView 6(35), VMD(19), and ChimeraX(36).

Following the initial QM/MM optimization, the QM layer of each copper site was extracted and capped at the β-carbons with hydrogen atoms.(37) Non-bonded parameters were optimized using the QM/MM optimized coordinates. Bonded parameters were optimized using QM layer-only optimized coordinates due to the need for Hessians. The capped QM layer-only for the bis-His, Cu_B_, and Cu_D_ sites contained 25, 42, and 34 atoms, respectively. Bonded parameters were developed for bonds between copper and coordinating ligand atoms, angles containing these bonds, and select dihedral and improper dihedral angles containing these bonds.

### Copper Lennard-Jones parameters

The 12-6 LJ model was used, which neglects charge-induced dipole and dipole-induced dipole interactions. Merz et al. have developed a 12-6-4 model to capture some of these missing interactions; however, the broad use and common implementation of the 12-6 LJ model in the CHARMM36 force field was the deciding factor for its use.(17,38)

To optimize LJ parameters for each copper ion in their individual sites, we tried the standard method of optimizing LJ parameters by scanning the copper ions with a He atom (see Discussion). Each isolated QM region including copper and the capped coordinating residues were frozen at the QM/MM optimized coordinates while a He atom was used as a probe to isolate LJ interactions with the copper ion itself. The resulting LJ parameters were used to optimize remaining parameters but yielded unphysical angle terms in the bis-His and Cu_D_ sites. Scans with other noble gas atoms resulted in similar LJ parameters.

To alleviate structural artifacts observed with the He scans a water distance matching method was developed. Available non-bonded parameters for solvated copper ions (Cu(I) or Cu(II))(39) were first used to develop an initial set of bonded parameters and partial charges. This effectively holds the copper in place while the LJ parameters are tuned to reflect the interactions with the local environment. A water molecule was then included in the QM region and optimized in QM/MM as a copper ligand. This copper-water distance was used as a reference value to tune the LJ parameters of the copper ion via MM minimizations using the initial parameter set in each site. Sigma and epsilon values were varied in 0.025 increments independently from the solvated ion values up to the He scan values. Each variation was used to MM minimize the 15 Å region with the 12-15 Å boundary frozen using Nanoscale Molecular Dynamics (NAMD)(40). The sigma and epsilon values yielding the MM copper-water distance that best matched the QM/MM optimized water distance were selected as the refined LJ parameter set. Refined LJ values and corresponding Cu-water distances are provided in the SI (Table S2 and Fig. S8-10).

### Partial atomic charges

Optimization of partial atomic charges in the CHARMM36 force field defines each water accessible atom as a water-site. This optimization is based on reproducing water-site water QM interactions with water-site TIP3P MM interactions. ffTK was used to optimize partial charges of the capped amino acid ligand systems optimized from the QM/MM coordinates in the previous step, with the standard CHARMM36 charge of +0.09 assigned to aliphatic hydrogens. By default, ffTK uses HF/6-31G(d) to optimize these water positions, and HF and MP2/6-31G(d) to extract the relevant QM data for charge fitting; we used MPW1K with the optimization basis sets to improve the quality of this fitting data.(33,41) Each water accessible atom has a water molecule placed 2.0 Å away, then the water-atom distance is QM optimized with the remaining structure frozen. Water interaction distance, energy, and the compound dipole moment are then used to fit the partial charges.(18) Charge optimization was performed iteratively until partial charges converged. Per atom partial charge magnitude and sign were assessed by comparison with Mullikan(42) and CHELP-G(43) charges in addition to objective function fit. Each water interaction site is treated as a donor (interacting with O of water), acceptor (interacting with H of water), or both, depending on the objective function fit and resulting partial charge parameter set.

### Bonded parameters

Bonds were developed between the coppers and atoms coordinating them. Angles and select dihedrals containing these new bonds were also developed. QM geometries were used to determine target bond and angle equilibrium values, while the internal-coordinate Hessian was used to determine bond and angle force constants. The quality of the parameter set was measured using an objective function defined by Mayne et al.,(18) which penalizes discrepancies in both equilibrium geometries and energy changes upon deformation. The copper parameterization regions contain added capping hydrogen atoms that do not exist in the whole pMMO system. During bonded parameter optimization, partial charge from the β-carbon (CB) was pulled to the capping hydrogen (HB) atom and then returned to CB when parameters were installed into the whole protein systems. Dihedrals that contained the newly developed bonds were considered. With metal ions bridging multiple amino acid ligands, many possible dihedrals can be defined. Dihedral angles that contain copper as a central atom or contain multiple bonds from aromatic imidazole rings are known to have rigid structures and were therefore excluded.(17) We performed relaxed torsion scans for the remaining dihedrals and fit dihedral parameters when the scans showed periodic behavior with energy minima of at least 5 kcal/mol.

A difficulty we encountered in this process arises from isolating the metal-coordinating sites for QM optimization to extract the Hessian for bond and angle fit. Geometry optimization is necessary to define force constants, but the lack of surrounding protein environment results in geometry shifts upon optimization. Methods like partial Hessian vibrational analysis (PHVA) may potentially address this problem in the future, permitting fits to the QM/MM optimized geometry; however, applying them to large protein systems is not standard. Additionally, there are outstanding questions on the output of frequencies from this method. (44) Therefore, we corrected force constants and equilibrium values empirically where they deviated from the QM/MM geometries as detailed below.

### Molecular dynamics simulations

The optimized copper bonded model parameters were tested in simulations run in GROMACS 2022.5 using CHARMM36 parameters for the remainder of the protein,(45–47) lipids,(48,49) and ions, with TIP3P used as the water model(50). The system was minimized using the steepest descent algorithm, with position restraints on heavy protein backbone atoms, heavy protein side-chain atoms, and lipid phosphorous atoms with force constants of 4000, 2000, and 1000 kJ/mol-nm^2^, respectively, in addition to dihedral restraints on lipid double bond positions with force constant of 1000 kJ/mol-rad^2^. The system was then equilibrated over six steps with decreasing restraints. The first two steps were run in the NVT ensemble for 125 ps each, first using the previously described restraints, then decreasing to 2000, 1000, 400, and 400. The next four steps were run in the NPT ensemble at 125 ps each, starting with restraints of 1000, 500, 400, and 200, decreasing to 500, 200, 200, and 200, then decreasing to 200, 50, 40, and 100, and finally decreasing to 50, 0.0, 0.0, and 0.0. Restraints were completely released during the production runs. The NVT and first two NPT steps used a 1.0 fs timestep, while the last two NPT steps and production runs used a 2.0 fs timestep. The LINCS(51) algorithm was used to constrain bonds involving hydrogen atoms. NVT steps used the v-rescale thermostat to maintain the temperature, with a time coupling constant of 1.0 ps. NPT steps and production used the same thermostat and the C-rescale barostat to semi-isotropically maintain the pressure, with a time coupling constant of 5.0 ps. A 12 Å cutoff was used for Van-der-Waals interactions, with the force-switch function applied from 10 to 12 Å for a smooth decay to zero. The particle-mesh Ewald method was used to calculate long-range electrostatic interactions with a 12 Å cutoff.

Three replicas were run initially for 350 ns each in the NPT ensemble at 310.15 K and 1 bar. When persistent deviations from cryo-EM and QM/MM reference geometries were observed, the relevant parameters were adjusted, and the simulations were restarted to evaluate the revised models (see Discussion). Since pMMO is a homotrimer, each replica provides three copies of the copper sites. Histograms of each bond, angle, and parameterized dihedral were plotted and compared to the cryo-EM and QM/MM optimized values (Fig. S2-S4). Since cryo-EM structures represent an ensemble of geometries, we used both the cryo-EM and QM/MM as references to the sampled distributions. If the cryo-EM or QM/MM value fell within 2σ of the mean of the parameter distribution, the corresponding parameters were considered validated.

## Results and discussion

### Copper Lennard-Jones parameters

Obtaining reliable metal ion LJ parameters is key since they are the foundation of the parameterization scheme. Initially, we attempted to use a He atom scan to optimize LJ parameters for each coordination site.(52,53) This is done by optimizing the position of a He atom and scanning out from the metal ion using the frozen coordinates of the QM layer. However, copper LJ parameters obtained using this method caused distortions in the bond and angle optimizations in the bis-His and Cu_D_ sites (Table S1). While the He atom scan method has worked successfully for rigid cobalt coordination sites,(54) these copper sites in pMMO have lower coordination numbers and more ligand flexibility. The scans resulted in large r_min_/2 values that pushed away the imidazole rings during the bond and angle parameter fitting processes, resulting in unphysical structural distortions. The presence of explicit water ligands did not prevent these distortions.

As an alternative route to obtain LJ parameters, we used CHARMM36 LJ parameters for solvated Cu(I) and Cu(II) ions and developed a preliminary set of partial charges and bonded parameters.(39) Then, each site was optimized in QM/MM with a water molecule in the QM region in the first coordination sphere of the copper ion. The Cu_B_ site contains two waters in the first coordination sphere of the metal ion, but one water is participating in a hydrogen bond with a nearby backbone carbonyl group, so the other water was selected (Table S2). Using this preliminary parameter set, each site was then MM minimized while tuning the LJ parameters (ε and r_min_/2) to match the reference QM/MM Cu-water distance. Heatmaps of Cu-water distances showing the range of Cu LJ parameters tested for the Cu LJ parameter refinement sets can be found in the SI (Fig. S8-10). These tuned LJ parameters were then used to optimize a final parameter set in each metal site.

While this alternative method worked well for the Cu_B_ and Cu_D_ sites, which have cryo-EM resolved waters, it produced unreasonably high partial charges and structural distortions in the bis-His site, which lacks resolved structural water. Since the solvated Cu(I) LJ parameters produced reasonable charges and bonded parameters, they were selected for the bis-His site.

### Partial atomic charges

Using water interaction profiles is a standard method in ffTK to optimize the partial atomic charges of each atom in the systems, aliphatic hydrogens excepted. The optimized partial charges of each copper and their respective coordinating atoms are shown in Table 1 in comparison with default CHARMM36 charges. Complete sets of partial charges can be found in Tables S3-S5.

**Table 1.** Partial charges of all coppers and coordinating atoms. All modified charges can be found in Tables S3-S5. Superscripts (a = solvated ion LJ; b = water matching LJ).

| **Copper Site** | **Atom** | **CHARMM36 Charge** | **Optimized Partial Charges** |
|---|---|---|---|
| bis-His | BSHS (Cu<sup>1+</sup>) | 1.000 | 0.522<sup>a</sup> |
| bis-His | ND1(H48), ND1(H72) | -0.700 | -0.433<sup>a</sup> |
| Cu<sub>B</sub> | CUBR (Cu<sup>2+</sup>) | 2.000 | 0.720<sup>b</sup> |
| Cu<sub>B</sub> | N (H33) | -0.960 | -0.3115<sup>b</sup> |
| Cu<sub>B</sub> | ND1(H33), ND1(H137) | -0.700 | -0.2625<sup>b</sup> |
| Cu<sub>B</sub> | NE2(H139) | -0.700 | -0.3005<sup>b</sup> |
| Cu<sub>D</sub> | CUDR (Cu<sup>1+</sup>) | 1.000 | 0.347<sup>b</sup> |
| Cu<sub>D</sub> | NE2(H231), NE2(H245) | -0.700 | -0.117<sup>b</sup> |
| Cu<sub>D</sub> | OD1 (N227) | -0.550 | -0.127<sup>b</sup> |

### Bond and angle parameters

All bond and angle parameters were fit simultaneously as described in the methods section. Fig. 2 shows each parameterized copper site and details the atom names used in the developed parameter sets. Atom types across coordinating residues in the bis-His and Cu_D_ sites are symmetric, which result in symmetric parameters. In the Cu_B_ site, histidine coordination is not symmetric. Therefore, new atom types for coordinating N atoms in His 137 and His 139 were introduced and assigned parameters by analogy to the existing N atoms describing internal connections to the remaining imidazole ring to allow each histidine to coordinate individually. Equilibrium values, force constants, and MD average values, in addition to the structural measurements corresponding to the parameters across cryo-EM, QM/MM, and QM structures are shown in Tables S2-S4. Fig. 3 shows the structural distributions across a simulation trajectory.

**Figure 2.**
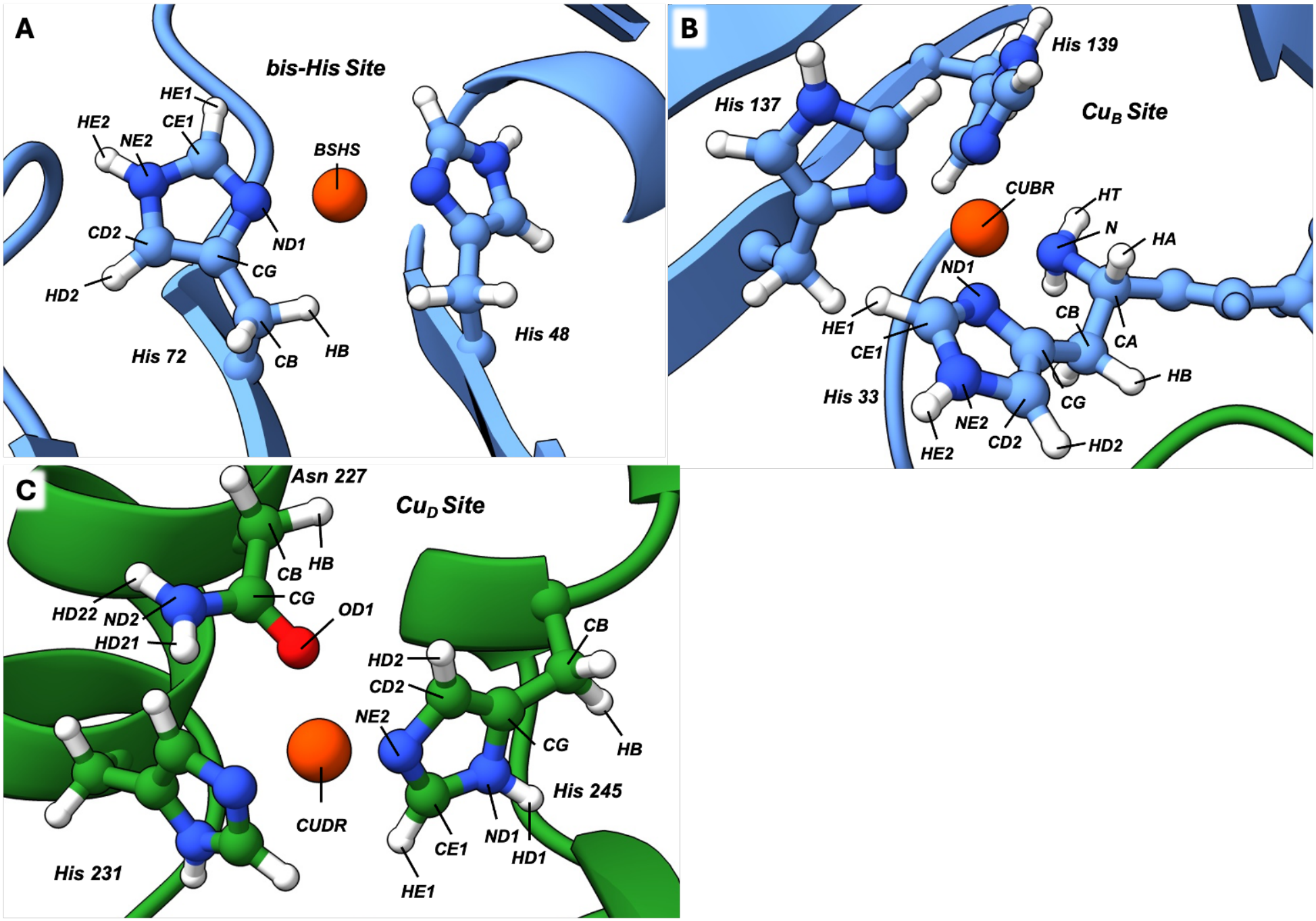
Detailed structures of the three parameterized copper sites, A) bis-His, B) Cu_B_, and C) Cu_D_. Atom labels match those used in the parameterization process.

**Figure 3.**
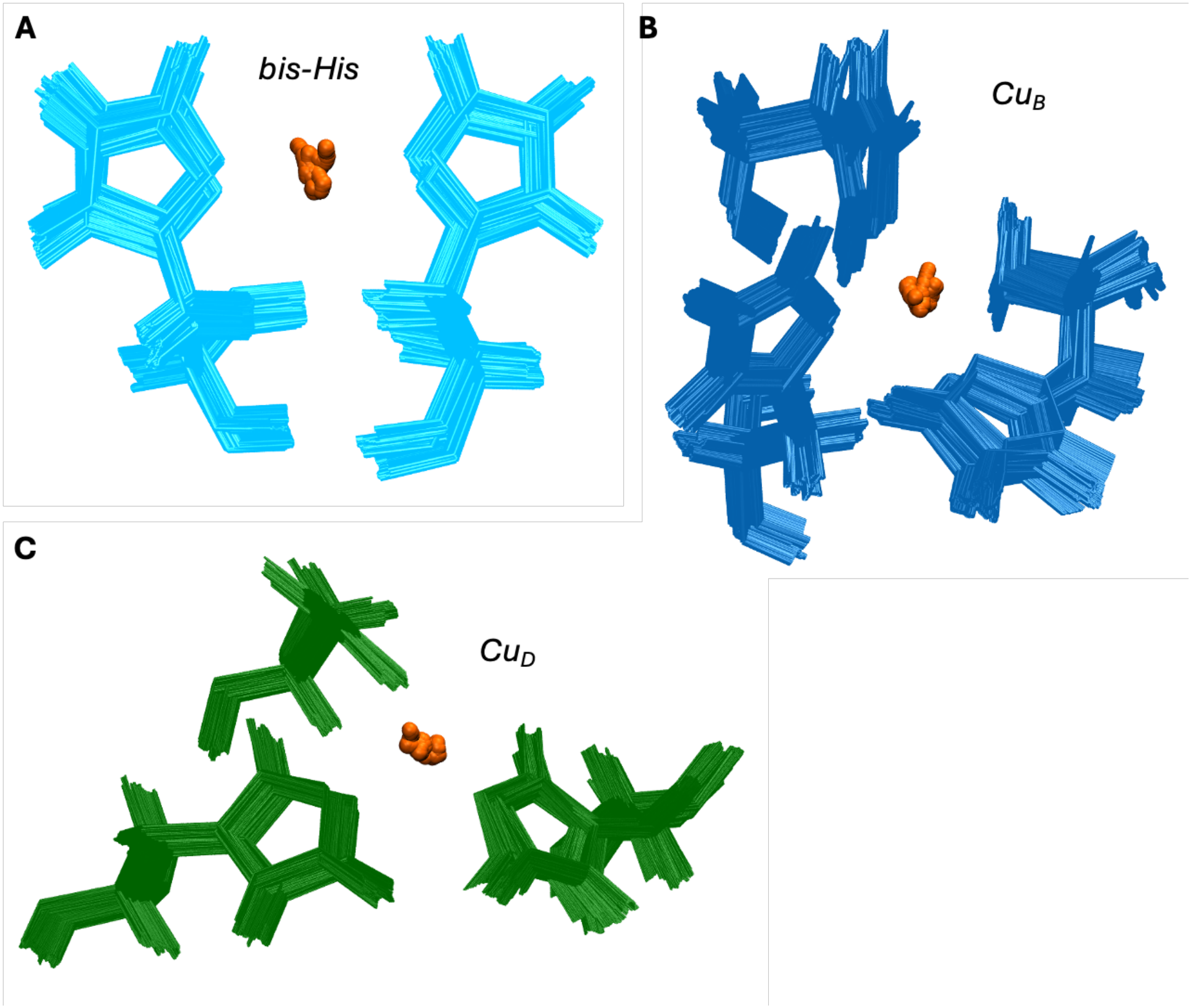
Overlays of 25 aligned copper site conformations from 50 ns of simulations highlight the structural stability of the parameters in the A) bis-His, B) Cu_B_, and C) Cu_D_ sites.

### Potential Cu_D_ site plasticity

Only two measurement distributions failed validation criteria described in the methods: the ND1-CUDR-NE2 angle between H33 and H139 in Cu_B_ and the NE2-CUDR-NE2 angle between H231 and H245 in Cu_D_ (Fig. S2 and S3). The QM optimized geometries of these angles deviated from the cryo-EM and optimized QM/MM geometries by 21.1 and 17.6 degrees in the Cu_B_ site, and 52.7 and 44.9 degrees in the Cu_D_ site. These deviations indicate that, in both sites, the isolated first-shell ligands favor coordination geometries distinct from those observed in the protein environment. This is consistent with the experimentally resolved geometries reflecting contributions from the surrounding protein scaffold and hydration in addition to the intrinsic preferences of the coordinating ligands.

We therefore tested two approaches for correcting these deviations in the bonded models: setting the force constants for the affected angle to zero or shifting its equilibrium value to the QM/MM geometry while retaining original force constant. New simulations were run to test the effects of both approaches. In Cu_B_, removing the force constant enabled sampling closer to the reference but also shifted sampling to an even lower angle (Fig. S3). Shifting the equilibrium angle to the QM/MM value restored agreement with the reference structure, without altering any of the other parameter distributions (Fig. S3). Thus, setting this angle to the QM/MM geometry is presented in the final parameter set. In Cu_D_, both approaches restored sampling of the experimentally supported geometry. In this case, removing the angular force constant additionally allowed the site to sample the first shell favored geometry ∼45% of time (Fig. 4, S2). As for the Cu_B_ site, the QM/MM equilibrium angle holds the system in the cryo-EM-like geometry without distorting the remaining ligand geometries, supporting the internal consistency of the parameter set.

**Figure 4.**
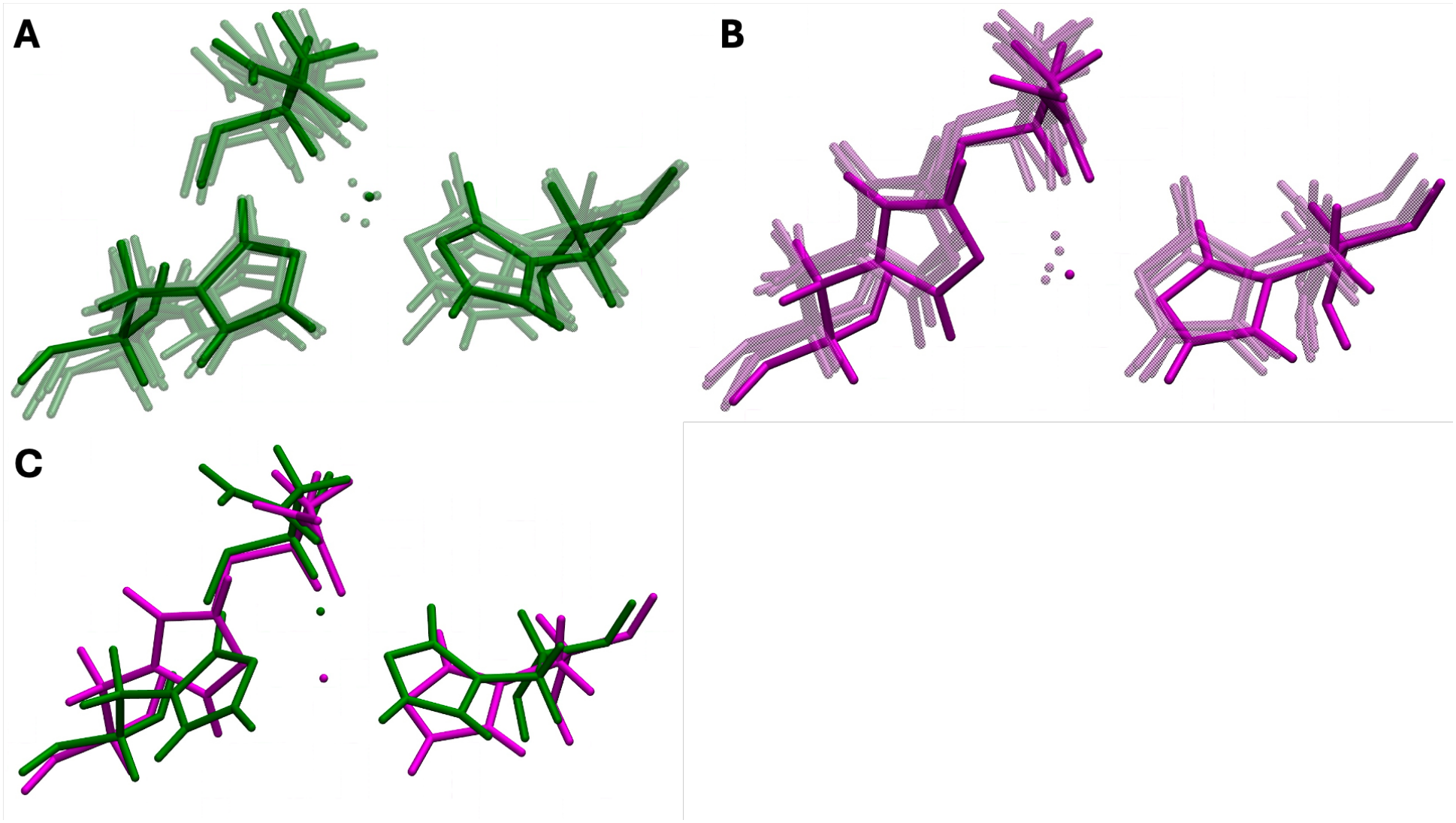
Representative dynamics of the Cu_D_ site shown via transparent structures of A) the cryo-EM conformation and B) the first-shell preferred conformation. C) Two representative snapshots overlaying the cryo-EM conformation (green) and the first-shell preferred conformation (purple).

The first-shell preferred Cu_D_ geometry is particularly intriguing because it closely resembles the aforementioned coordination state observed in AMO in which a lipid density was observed between simultaneously occupied sites corresponding to Cu_C_ and Cu_D_.(16) (Fig. S5) This similarity motivated further investigation of whether the Cu_D_ geometry sampled in the classical simulations in which the angle force constant is turned off represents a physically accessible coordination state rather than an artifact of the parameterization.

To test this, five snapshots of each configuration from the simulations were selected for QM/MM optimization followed by higher level single point energy calculations. The first-shell preferred geometries all remained stable upon QM/MM optimization, and their average QM energy was only 2.32 kcal/mol using MPW1K and 1.19 kcal/mol using M11-L higher than average energy of the cryo-EM-like geometries (also sampled from the simulation and optimized in QM/MM). We further performed QM/MM scans of the NE2-CUDR-NE2 angle and found that starting from either geometry shows a local minimum but cannot transition to the other minimum, indicating motions beyond the angle are essential to stabilize the conformational switch (Fig. S11, S12).

Noting that one of the His231 dihedral angles (dihedral H231:CA-CB-CG-ND1) seemed to also consistently change between the conformations, we tested a QM/MM scan of this dihedral starting from the first shell preferred conformation and rotating toward the cryo-EM dihedral angle (Fig. S13). This scan connects two minima and induces the expected first-shell preferred to cryo-change in the NE2-CUDR-NE2 angle. However, the first shell preferred geometry remains more stable in this scan due to energetic contribution from the MM region, indicating a more nuanced coupling between the first-shell and surrounding protein.

Collectively, these results suggest the first-shell preferred geometry could be a thermodynamically accessible Cu_D_ coordination state. If it is, the surrounding protein and hydration environment would bias Cu_D_ toward the experimentally observed coordination geometry while still allowing access to a distinct state favored intrinsically by the first-shell ligands. However, relative free energy of this conformation and the energetic barrier to transition between conformations must be verified in future QM/MM simulations that are beyond the scope of the present work. Given the potential relevance of this conformational plasticity, we provide two sets of parameters: one that maintains the cryo-EM coordination geometry by changing the equilibrium value and one that allows sampling of both the cryo-EM and first-shell preferred conformations by excluding the aforementioned angle force constant in the Cu_D_ site.

## Water Coordination

MD parameters were additionally validated against water interactions in the copper sites. Radial distribution functions (RDF) of water for copper in each site were compared to cryo-EM observed water distances. Experimental cryo-EM density suggests a relatively stable water in the Cu_D_ site, with a water molecule modeled 2.047 Å away from Cu_D_. While this exact Cu-water distance is prone to error, it is important to point out the relative stability of the coordination of this water demonstrated in the electron density map. This water is expected to be labile, opening a coordination site for substrates to bind and chemistry to occur.(55) A peak in the RDF is observed near the QM/MM optimized distance in both Cu_D_ conformations (Fig. 5 and Table S2). However, the height of this peak in the alternate geometry decreases and shifts from 2.26 to 2.32 Å away from Cu, consistent with expected hydration deviations between conformations.

**Figure 5.**
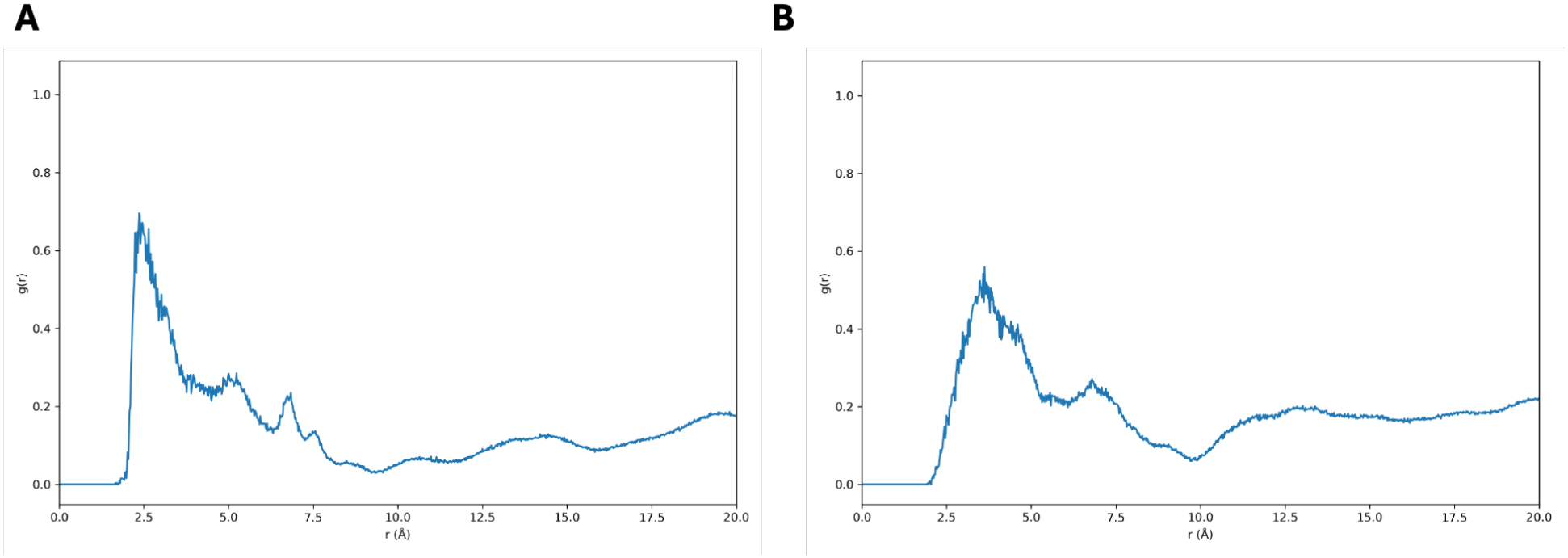
RDFs of water for copper in the Cu_D_ site for the A) cryo-EM conformation and B) first-shell preferred conformation. Cryo-EM density suggests a water-Cu_D_ distance of 2.047 Å.

## Conclusions

Herein we developed CHARMM36-compatible bonded models for three unique copper sites in *M. capsulatus* (Bath) pMMO, including bis-His, Cu_B_, and Cu_D_. Site specific partial charges and bonded parameters were derived iteratively using QM/MM, QM, and ffTK, and then validated by comparing MD ensemble averages against cryo-EM and QM/MM reference geometries. The resulting models maintained the distinct metal–ligand connectivity of each site while reproducing their coordination geometries and local hydration. They therefore provide a consistent classical framework for sampling how the copper sites respond to collective motions of the protein, membrane, substrates, and solvent.

The parameterization process also identified several challenges relevant to modeling flexible metalloprotein sites. LJ parameters derived from He atom scans did not reproduce the bis-His and Cu_D_ coordination environments, demonstrating that standard LJ optimization strategies are not necessarily transferable to low-coordinate metal-protein sites. Better agreement with cryo-EM and QM/MM structures was achieved by retaining solvated-ion LJ parameters for bis-His and refining those of the hydrated Cu_B_ and Cu_D_ sites against QM/MM Cu–water distances. This strategy extends the established use of water-interaction profiles for charge fitting in the CHARMM36 force field to the refinement of metal LJ parameters within their local protein environments.

Typically, parameter validation schemes involve overlaying minimized structures with experimental references. The parameter sets presented herein were validated successfully using this scheme. However, comparing distributions sampled during MD revealed further inconsistencies in two His-Cu-His angles introduced during QM optimization of isolated coordination clusters. Comparison of sampled parameter distributions with both cryo-EM and QM/MM references identified the specific angle terms responsible for these deviations and guided empirical refinement by either removing their force constants or setting their equilibrium values to the QM/MM optimized values. Water radial distribution functions provided an additional validation measure, showing hydration distances consistent with QM/MM geometries of cryo-EM structural waters. This combination of reference calculations, ensemble-based structural validation, and hydration analysis provides a practical workflow for developing site-specific bonded models for other structurally unique metalloprotein centers.

Most notably, we found that removing the angle restraint in the Cu_D_ model enabled sampling of both the cryo-EM geometry and the first-shell preferred coordination geometry. The first-shell preferred conformations remain stable following QM/MM minimization, suggesting this could be a relevant conformation. This is an intriguing possibility given that it resembles a coordination state observed in the homologous AMO active-site region. We therefore provide two Cu_D_ parameter sets: one with an angle parameter that maintains the experimentally resolved coordination geometry only and another that permits sampling of both conformations. However, the work herein does not independently establish the first-shell preferred geometry is thermodynamically meta-stable or kinetically accessible. QM/MM scans and simulations benchmarked against higher-level QM calculations will be essential to validate this geometry, quantify transitions between coordination states, and determine to what degree this conformational flexibility contributes to methane oxidation.

These models necessarily retain the inherent limitations of classical force fields. Their fixed bonding topology and nonpolarizable potential cannot describe changes in electronic structure, oxidation state, metal-ligand connectivity, or substrate chemical bond formation and cleavage. Their principal value is the efficient sampling of the complete membrane-embedded pMMO complex at spatial and temporal scales that remain impractical for QM/MM simulations. Subsequent QM/MM calculations, benchmarked against higher-level QM methods, will be required to refine the copper-site conformational landscape and test proposed reaction mechanisms. Used together, classical simulation and electronic structure methods can connect the collective dynamics of the full enzyme–membrane system to the local coordination changes and chemical steps underlying methane oxidation in methanotrophs.

## Data availability

Parameters are provided in the SI. Full data sets are available upon request.

## Author Contributions

All authors designed the research. JWP and JL parameterized the metal sites. JWP and PDR prepared the protein and membrane for simulations. JWP ran the simulations and collected the results. JWP and PDR analyzed the simulation data. JWP wrote the original manuscript and all authors edited and agreed on the final manuscript. JMJS and VSB directed and funded the research.

## Acknowledgements

The authors thank JC Gumbart for helpful discussion and guidance in the use of ffTK. This work was supported by the NIH NIGMS (R35GM143117), NIH R01GM144451, NSF MCB-2412821, and the computational resources provided by Expanse at the San Diego Supercomputing Center through the Advanced Cyberinfrastructure Coordination Ecosystem: Services and Support (ACCESS) program (allocation MCB200018) supported by NSF (Grant Nos. 2138259, 2138286, 2138307, 2137603, and 2138296), as well as the Center for High-Performance Computing (CHPC) at the University of Utah.

## Supporting material

Supplementary material contains supplementary tables S1-S8, supplementary figures S1-S13, and system setup details. Table S1 shows angle distortion data for LJ parameters from the He scan method. Table S2 provides LJ parameters from the copper-water matching method. Tables S3-S5 contain partial charges for the three copper sites. Table S6-S8 contain the bonded parameter values for the three copper sites. Figure S1 shows the site locations in pMMO and depictions of the QM/MM and QM subsystems. Figures S2-S4 show parameter histograms for the three sites. Figure S5 overlays the two Cu_D_ geometries with an AMO cryo-EM geometry. Figures S6-S7 show dihedral fits for the bis-His and Cu_B_ sites. Figures S8-S10 show heat maps for the water matching method parameter values tested. Figures S11-S13 show QM/MM angle or dihedral scans in the Cu_D_ site.

