## Supplemental Information for "Copper center parameterization of particulate methane monooxygenase reveals plasticity in Cu_D_ coordination"

| **Bis-His Site Angle** | **Cryo-EM** | **QM/MM Optimized** | **QM Optimized** | **Optimized in ffTK** |
| --- | --- | --- | --- | --- |
| **BSHS – ND1 – CG** | 125^°^ | 131^°^ | 126^°^ | 80^°^ |
| **BSHS – ND1 – CE1** | 120^°^ | 120^°^ | 127^°^ | 130^°^ |

Table S1. Angle optimization distortions from ffTK using LJ parameters from He scan method.

| **Copper Site** | **Copper-Water Starting Distance** | **Solvated Ion LJ (ε; r_min_/2)** | **QM/MM Optimized Distance (MPW1K)** | **MM Minimized Distance** | **New ε and r_min_/2 (kcal/mol; Å)** |
| --- | --- | --- | --- | --- | --- |
| **Bis-His** | 2.065 | -0.1852; 0.8620 | 2.793 | 2.812 | -0.375; 0.875 |
| **Cu_B_** | 2.309 | -0.1505; 0.7251 | 2.313 | 2.400 | -0.300; 0.850 |
| **Cu_D_** | 2.113 | -0.1852; 0.8620 | 2.180 | 2.178 | -0.525; 0.825 |

Table S2. Copper–water matching for refining of copper LJ parameters.

| **Atom type** | **CHARMM36** | **Solvated Ion LJ** | **Water Matching Refinement** | **Mulliken**  **(H48;H72)** | **CHELP-G**  **(H48;H72)** |
| --- | --- | --- | --- | --- | --- |
| CB (H48,H72) | -0.080 | -0.353 | -0.381 | -0.621;-0.584 | -0.243;-0.281 |
| HBx2 (H48,H72) | 0.09 | 0.09 | 0.09 | 0.263;  0.247 | 0.090;  0.104 |
| ND1 (H48,H72) | -0.700 | -0.433 | -0.831 | -0.423;-0.335 | -0.305;-0.344 |
| CG (H48,H72) | 0.220 | 0.477 | 0.858 | 0.675;0.654 | 0.249;0.261 |
| CE1 (H48,H72) | 0.250 | 0.025 | 0.242 | -0.600;-0.608 | 0.053;0.086 |
| HE1 (H48,H72) | 0.130 | 0.219 | 0.150 | 0.538;0.524 | 0.149;0.143 |
| NE2 (H48,H72) | -0.360 | -0.395 | -0.465 | -0.215;-0.166 | -0.174;-0.183 |
| HE2 (H48,H72) | 0.320 | 0.476 | 0.493 | 0.069;0.065 | 0.329;0.328 |
| CD2 (H48,H72) | -0.050 | -0.374 | -0.474 | -0.496;-0.472 | -0.216;-0.194 |
| HD2 (H48,H72) | 0.090 | 0.336 | 0.328 | 0.389;0.395 | 0.196;0.191 |
| BSHS | 1.000 | 0.522 | 0.800 | 0.682 | 0.371 |

Table S3. bis-His partial atomic charges. Mulliken and CHELP-G charges calculated using MPW1K with aug-cc-pVTZ basis set on all atoms. HB charges are not updated but are presented to show results from Mulliken and CHELP-G on those atoms; Mulliken and CHELP-G HB charges are averaged for 3 HB atoms, as present in the QM-only systems.

| **Atom Type** | **CHARMM36** | **Solvated Ion LJ** | **Water Matching Refinement** | **Mulliken** | **CHELP-G** |
| --- | --- | --- | --- | --- | --- |
| N (H33) | -0.96 | -0.3840 | -0.3115 | -0.028 | -0.438 |
| HT1 (H33) | 0.34 | 0.3100 | 0.314 | -0.113 | 0.262 |
| HT2 (H33) | 0.34 | 0.3100 | 0.314 | -0.136 | 0.220 |
| CA (H33) | 0.19 | 0.011 | 0.026 | -0.066 | 0.269 |
| HA (H33) | 0.09 | 0.09 | 0.09 | 0.182 | 0.026 |
| CB (H33) | -0.08 | -0.218 | -0.295 | -0.065 | -0.342 |
| HBx2 (H33) | 0.09 | 0.09 | 0.09 | 0.239 | 0.141 |
| ND1 (H33) | -0.70 | -0.335 | -0.2625 | -0.177 | -0.297 |
| CG (H33) | 0.22 | -0.032 | 0.12 | 0.449 | 0.236 |
| CE1 (H33) | 0.25 | -0.129 | -0.035 | -0.559 | 0.096 |
| HE1 (H33) | 0.13 | 0.257 | 0.238 | 0.676 | 0.097 |
| NE2 (H33) | -0.36 | -0.331 | -0.396 | -0.263 | -0.156 |
| HE2 (H33) | 0.32 | 0.470 | 0.469 | 0.020 | 0.349 |
| CD2 (H33) | -0.05 | -0.052 | -0.220 | -0.682 | -0.212 |
| HD2 (H33) | 0.09 | 0.337 | 0.388 | 0.471 | 0.220 |
| CB (H137) | -0.08 | 0.000 | -0.071 | -0.532 | -0.276 |
| HBx2 (H137) | 0.09 | 0.09 | 0.09 | 0.241 | 0.102 |
| ND1 (H137) | -0.70 | -0.335 | -0.2625 | -0.247 | -0.302 |
| CG (H137) | 0.22 | 0.074 | 0.267 | 0.398 | 0.260 |
| CE1 (H137) | 0.25 | -0.077 | -0.045 | -0.616 | 0.049 |
| HE1 (H137) | 0.13 | 0.267 | 0.182 | 0.550 | 0.112 |
| NE2 (H137) | -0.36 | -0.367 | -0.417 | -0.195 | -0.157 |
| HE2 (H137) | 0.32 | 0.443 | 0.501 | 0.022 | 0.345 |
| CD2 (H137) | -0.05 | -0.285 | -0.288 | -0.645 | -0.209 |
| HD2 (H137) | 0.09 | 0.411 | 0.295 | 0.022 | 0.211 |
| CB (H139) | -0.090 | -0.152 | -0.093 | -0.544 | -0.261 |
| HBx2 (H139) | 0.09 | 0.09 | 0.09 | 0.258 | 0.118 |
| ND1 (H139) | -0.360 | -0.359 | -0.326 | -0.295 | -0.363 |
| HD1 (H139) | 0.320 | 0.462 | 0.501 | 0.036 | 0.382 |
| CG (H139) | -0.050 | 0.076 | -0.062 | 0.565 | 0.300 |
| CE1 (H139) | 0.250 | -0.135 | -0.097 | -0.486 | 0.052 |
| HE1 (H139) | 0.130 | 0.297 | 0.289 | 0.455 | 0.158 |
| NE2 (H139) | -0.700 | -0.373 | -0.3005 | 0.327 | -0.131 |
| CD2 (H139) | 0.220 | 0.046 | 0.009 | -0.649 | -0.280 |
| HD2 (H139) | 0.100 | 0.152 | 0.222 | 0.216 | 0.182 |
| CUBR | 2.000 | 1.011 | 0.717 | 1.577 | 0.632 |

Table S4. Cu_B_ partial atomic charges. Mulliken and CHELP-G charges calculated using MPW1K with aug-cc-pVTZ basis set on all atoms. HB charges are not updated but are presented to show results from Mulliken and CHELP-G on those atoms; Mulliken and CHELP-G HB charges are averaged for 3 HB atoms, and HA charges are averaged for 2 HA atoms, as present in the QM-only systems.

| **Atom Type** | **CHARMM36** | **Solvated Ion LJ** | **Water Matching Refinement** | **Mulliken**  **(H231;H245)** | **CHELP-G**  **(H231;H245)** |
| --- | --- | --- | --- | --- | --- |
| CB (H231,H245) | -0.09 | -0.179 | -0.202 | -0.569;-0.573 | -0.394;-0.260 |
| HBx2 (H231,H245) | 0.09 | 0.09 | 0.09 | 0.236;  0.245 | 0.138;  0.103 |
| ND1 (H231,H245) | -0.36 | -0.449 | -0.449 | -0.298;-0.227 | -0.269;-0.271 |
| HD1 (H231,H245) | 0.32 | 0.393 | 0.446 | 0.008;-0.001 | 0.326;0.322 |
| CG (H231,H245) | -0.05 | 0.516 | 0.549 | 0.708;0.582 | 0.177;0.167 |
| CE1 (H231,H245) | 0.25 | 0.278 | -0.237 | -0.641;-0.586 | 0.133;0.084 |
| HE1 (H231,H245) | 0.13 | 0.169 | 0.288 | 0.592;0.576 | 0.110;0.127 |
| NE2 (H231,H245) | -0.70 | -0.614 | -0.117 | -0.571;-0.543 | -0.380;-0.316 |
| CD2 (H231,H245) | 0.22 | -0.448 | -0.336 | -0.455;-0.326 | -0.019;-0.075 |
| HD2 (H231,H245) | 0.10 | 0.117 | 0.045 | 0.550;0.431 | 0.091;0.133 |
|  | | | | (N227) | (N227) |
| CB (N227) | -0.18 | -0.069 | 0.156 | -0.591 | -0.465 |
| HBx2 (N227) | 0.09 | 0.09 | 0.09 | 0.225 | 0.148 |
| CG (N227) | 0.55 | 0.798 | -0.253 | 0.650 | 0.761 |
| OD1 (N227) | -0.55 | -0.588 | -0.127 | -0.650 | -0.525 |
| ND2 (N227) | -0.62 | -0.938 | -0.412 | -0.278 | -0.823 |
| HD21 (N227) | 0.32 | 0.440 | 0.470 | 0.033 | 0.380 |
| HD22 (N227) | 0.30 | 0.424 | 0.302 | 0.084 | 0.387 |
| CUDR | 1.00 | 0.827 | 0.347 | 0.979 | 0.431 |

Table S5. Cu_D_ partial atomic charges. Mulliken and CHELP-G charges calculated using MPW1K with aug-cc-pVTZ basis set on all atoms. HB charges are not updated but are presented to show results from Mulliken and CHELP-G on those atoms; Mulliken and CHELP-G HB charges are averaged for 3 HB atoms, as present in the QM-only systems.

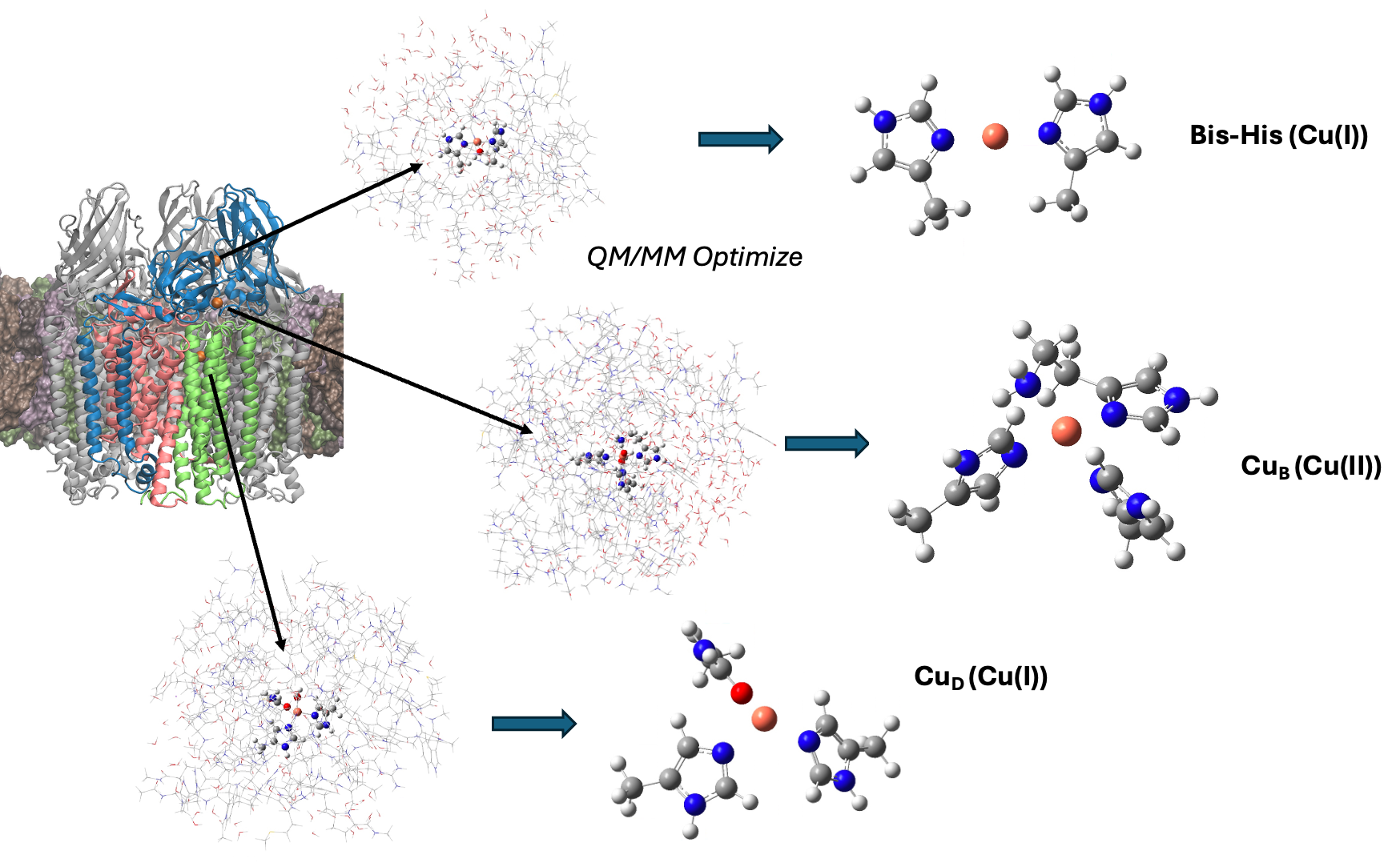

Figure S1. bis-His, Cu_B_, and Cu_D_ locations in pMMO, shown with the 15 Å QM/MM system and the isolated QM region for each site.

|  |  |  |  | **MD** | | | |
| --- | --- | --- | --- | --- | --- | --- | --- |
| **Bis-His** | **Cryo-EM** | **QM/MM** | **QM** | **Optimized Equilibrium Value** | **Optimized Force Constant (kcal/mol*unit)** | **Average**  **(3 replicas x 3 sites)** | **SD** |
| Bond Distance (Å) | ----- | ----- | ----- | ----- | ----- | ----- | ----- |
| BSHS-ND1(H48) | 1.990 | 1.960 | 1.893 | 1.916 | 118.2 | 1.905 | 0.051 |
| BSHS-ND1(H72) | 1.985 | 1.938 | 1.893 | 1.916 | 118.2 | 1.903 | 0.0515 |
| Angle (degrees) | ----- | ----- | ----- | ----- | ----- | ----- | ----- |
| BSHS-ND1-CG(H48) | 124.9 | 131.5 | 126.5 | 135.5 | 27.2 | 128.853 | 4.603 |
| BSHS-ND1-CE1(H48) | 114.6 | 119.6 | 126.5 | 126.0 | 16.4 | 124.399 | 4.569 |
| BSHS-ND1-CG(H72) | 126.3 | 130.0 | 126.4 | 135.5 | 27.2 | 132.559 | 4.492 |
| BSHS-ND1-CE1(H72) | 125.9 | 120.9 | 126.5 | 126.0 | 16.4 | 121.017 | 4.4715 |
| ND1(H48)-BSHS-ND1(H72) | 166.0 | 159.9 | 179.8 | 179.8 | 13.8 | 168.031 | 6.0025 |
| Dihedral (degrees) | ----- | ----- | ----- | **Periodicity (n);Delta** | ----- | ----- | ----- |
| BSHS-ND1-CG-CB(H48) | -43.0 | -14.3 | 0.1 | 1;180 | 9.9 | -3.362 | 11.5895 |
| BSHS-ND1-CG-CB(H72) | 16.1 | -7.5 | 0.1 | 1;180 | 9.9 | -0.450 | 10.919 |

Table S6. Bonded parameters in the bis-His site compared across geometries involved in this study. Unit is Å or degrees, depending on the corresponding parameter.

|  |  |  |  | **MD** | | | |
| --- | --- | --- | --- | --- | --- | --- | --- |
| **Cu_B_** | **Cryo-EM** | **QM/MM** | **QM** | **Optimized Equilibrium Value** | **Optimized Force Constant (kcal/mol*unit)** | **Average**  **(3 replicas x 3 sites)** | **SD** |
| Bond Distance (Å) | ----- | ----- | ----- | ----- | ----- | ----- | ----- |
| CUBR-N(H33) | 2.353 | 2.025 | 2.049 | 2.131 | 85.8 | 2.049 | 0.062 |
| CUBR-ND1(H33) | 1.947 | 2.040 | 1.977 | 1.988 | 34.4 | 2.029 | 0.082 |
| CUBR-ND1(H137) | 2.164 | 2.109 | 1.993 | 2.015 | 69.5 | 2.008 | 0.065 |
| CUBR-ND1(H139) | 1.948 | 2.069 | 2.002 | 1.971 | 76.5 | 1.990 | 0.061 |
| Angle (degrees) | ----- | ----- | ----- | ----- | ----- | ----- | ----- |
| CUBR-N-CA(H33) | 102.1 | 119.5 | 119.3 | 124.7 | 79.5 | 121.076 | 3.424 |
| CUBR-N-HT1,HT2(H33) | 105.9,94.5 | 109.7,103.3 | 107.1,107.7 | 115.6 | 34.6 | 104.712, 104.708 | 4.9798, 4.872 |
| CUBR-ND1-CG(H137) | 125.1 | 134.5 | 126.5 | 124.8 | 18.2 | 131.602 | 4.3975 |
| CUBR-ND1-CE1(H137) | 130.3 | 117.7 | 126.4 | 121.5 | 32.6 | 121.271 | 4.232 |
| ND1(H33)-CUBR-ND1(H137) | 89.6 | 93.4 | 95.1 | 93.0 | 38.2 | 92.746 | 3.8505 |
| ND1(H33)-CUBR-NE2(H139) | 173.7 | 170.2 | 153.7 | 152.6 | 43.1 | 166.867 | 4.1735 |
| ND1(H137)-CUBR-NE2(H139) | 87.0 | 87.6 | 93.3 | 90.6 | 42.1 | 86.082 | 3.888 |
| N(H33)-CUBR-ND1(H33) | 97.0 | 91.7 | 92.2 | 94.6 | 36.3 | 90.967 | 3.213 |
| N(H33)-CUBR-ND1(H137) | 155.0 | 174.7 | 152.9 | 151.9 | 26.1 | 155.767 | 5.3855 |
| N(H33)-CUBR-NE2(H139) | 84.0 | 87.5 | 91.5 | 92.3 | 45.1 | 85.293 | 3.9925 |
| CUBR-NE2-CD2(H139) | 117.2 | 128.6 | 125.7 | 122.6 | 7.2 | 127.479 | 5.3385 |
| CUBR-NE2-CE1(H139) | 137.9 | 124.9 | 127.9 | 124.2 | 26.0 | 125.306 | 4.8965 |
| CUBR-ND1-CG(H33) | 123.0 | 124.8 | 127.6 | 124.4 | 40.8 | 125.847 | 3.394 |
| CUBR-ND1-CE1(H33) | 129.7 | 127.8 | 125.1 | 115.0 | 14.4 | 127.453 | 3.855 |
| Dihedral (degrees) | ----- | ----- | ----- | **Periodicity (n);Delta** | ----- | ----- | ----- |
| CUBR-ND1-CG-CB(H33) | -0.57 | -0.62355 | -8.21513 | 1;180 | 50.0 | -1.761 | 6.3715 |
| CUBR-ND1-CG-CB(H137) | -16.75 | -16.72980 | -2.64169 | 1;180 | 50.0 | -3.413 | 6.5315 |
| CUBR-N-CA-CB(H33) | 54.52 | 54.50698 | 58.16462 | 1;0 | 6.97 | 52.273 | 17.718 |

Table S7. Bonded parameters in the Cu_B_ site compared across geometries involved in this study (average values shown are from the Cu_D_ ND1(H33)-CUBR-NE2(H139) equilibrium angle set to QM/MM value simulations). Unit is Å or degrees, depending on the corresponding parameter.

|  |  |  |  | **MD** | | | |
| --- | --- | --- | --- | --- | --- | --- | --- |
| **Cu_D_** | **Cryo-EM** | **QM/MM** | **QM** | **Optimized Equilibrium Value** | **Optimized Force Constant (kcal/mol*unit)** | **Average**  **(3 replicas x 3 sites)** | **SD** |
| Bond Distance (Å) | ----- | ----- | ----- | ----- | ----- | ----- | ----- |
| CUDR-OD1(N227) | 2.080 | 2.222 | 2.259 | 2.245 | 59.4 | 2.263 | 0.0705 |
| CUDR-NE2(H231) | 1.913 | 2.044 | 1.935 | 1.901 | 93.2 | 1.927 | 0.0565 |
| CUDR-NE2(H245) | 1.857 | 2.029 | 1.928 | 1.901 | 93.2 | 1.932 | 0.057 |
| Angle (degrees) | ----- | ----- | ----- | ----- | ----- | ----- | ----- |
| NE2(H231)-CUDR-OD1(N227) | 104.3 | 99.6 | 101.3 | 102.4 | 20.8 | 102.977 | 5.797 |
| NE2(H245)-CUDR-OD1(N227) | 100.4 | 98.9 | 97.0 | 102.4 | 20.8 | 103.501 | 5.8265 |
| NE2(H231)-CUDR-NE2(H245) | 108.8 | 116.6 | 161.5 | 163.5 | 30.0 | 114.941 | 5.513 |
| CG-OD1(N227)-CUDR | 139.8 | 135.4 | 136.5 | 136.9 | 26.6 | 135.998 | 5.473 |
| CD2-NE2(H231)-CUDR | 117.6 | 122.8 | 124.2 | 128.1 | 9.0 | 124.398 | 5.862 |
| CE1-NE2(H231)-CUDR | 135.7 | 124.9 | 129.3 | 130.2 | 37.7 | 126.867 | 4.642 |
| CD2-NE2(H245)-CUDR | 122.5 | 121.4 | 123.6 | 128.1 | 9.0 | 123.696 | 6.146 |
| CE1-NE2(H245)-CUDR | 127.2 | 129.9 | 130.0 | 130.2 | 37.7 | 127.514 | 4.47 |

Table S8. Bonded parameters in the Cu_D_ site compared across geometries involved in this study (average values shown are from the Cu_D_ NE2-CUDR-NE2 equilibrium angle set to QM/MM value simulations). Unit is Å or degrees, depending on the corresponding parameter.

**Histograms of parameter distributions**

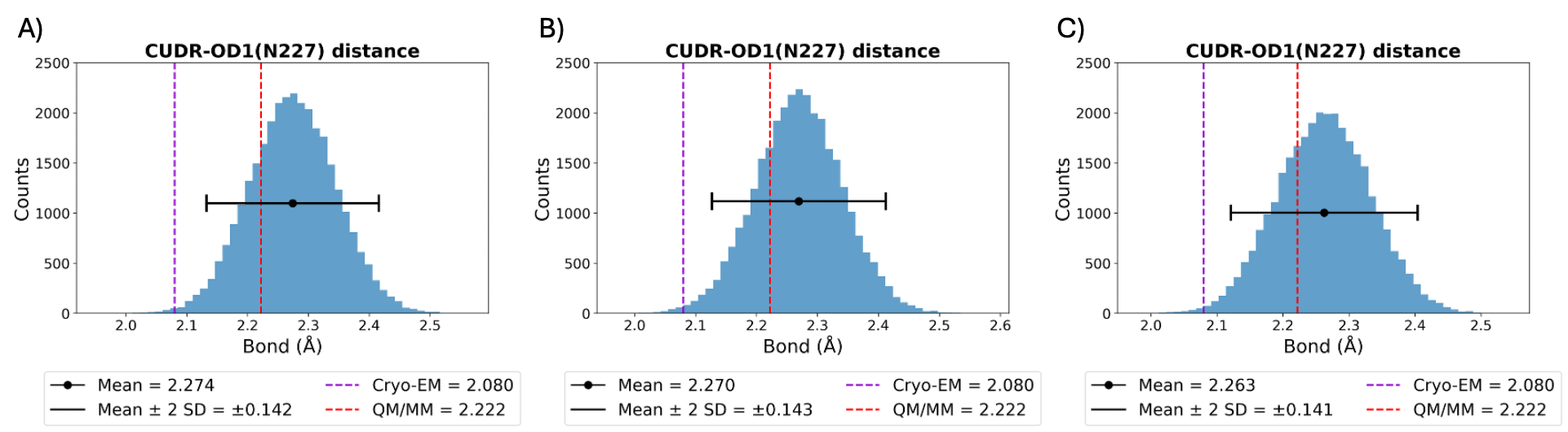

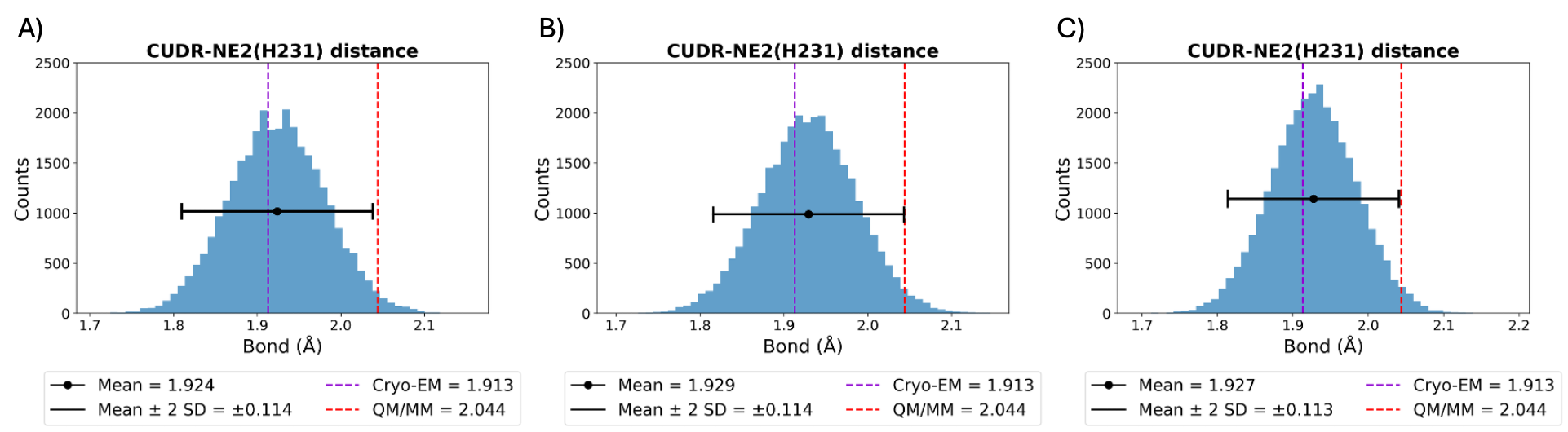

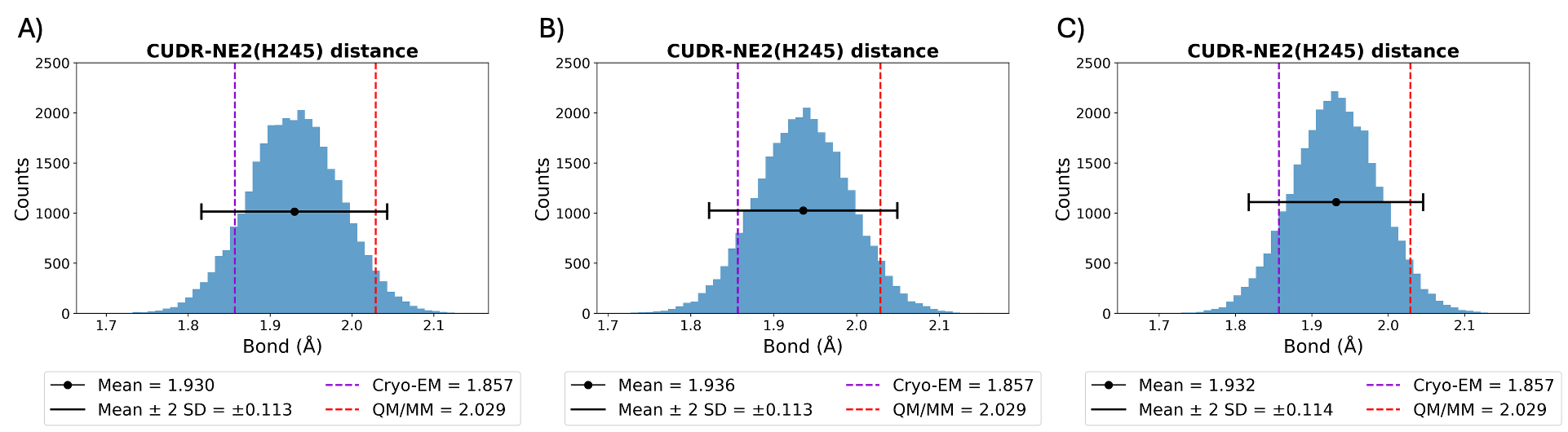

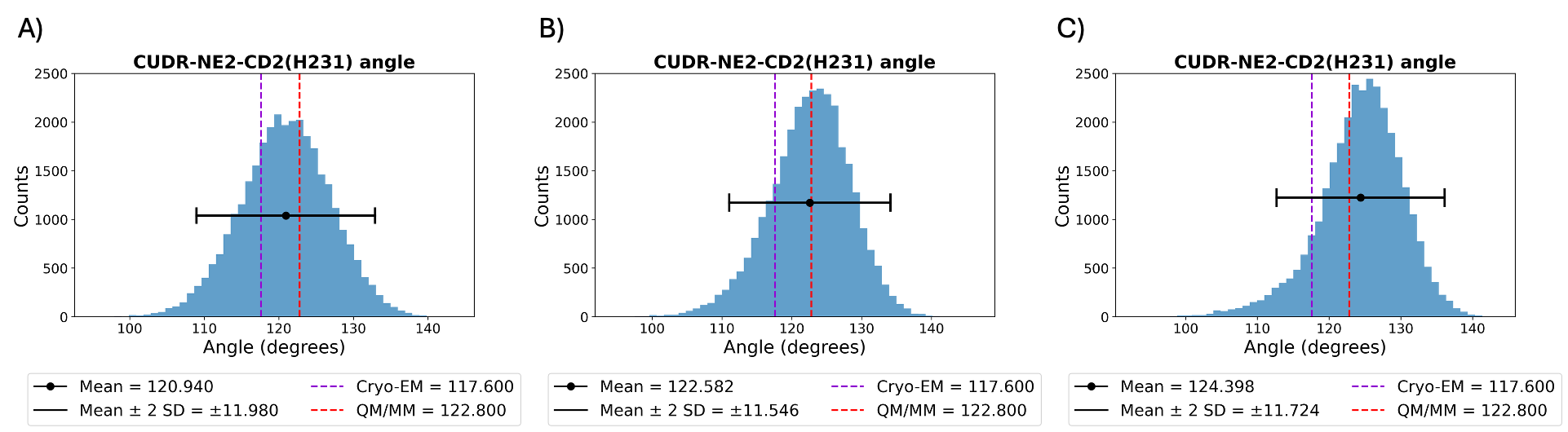

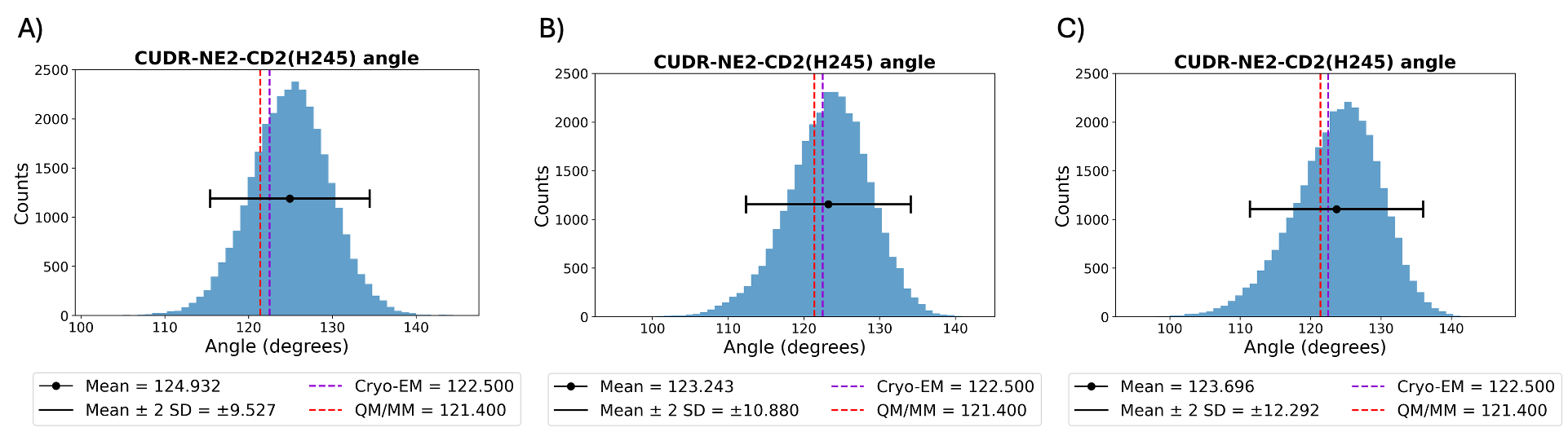

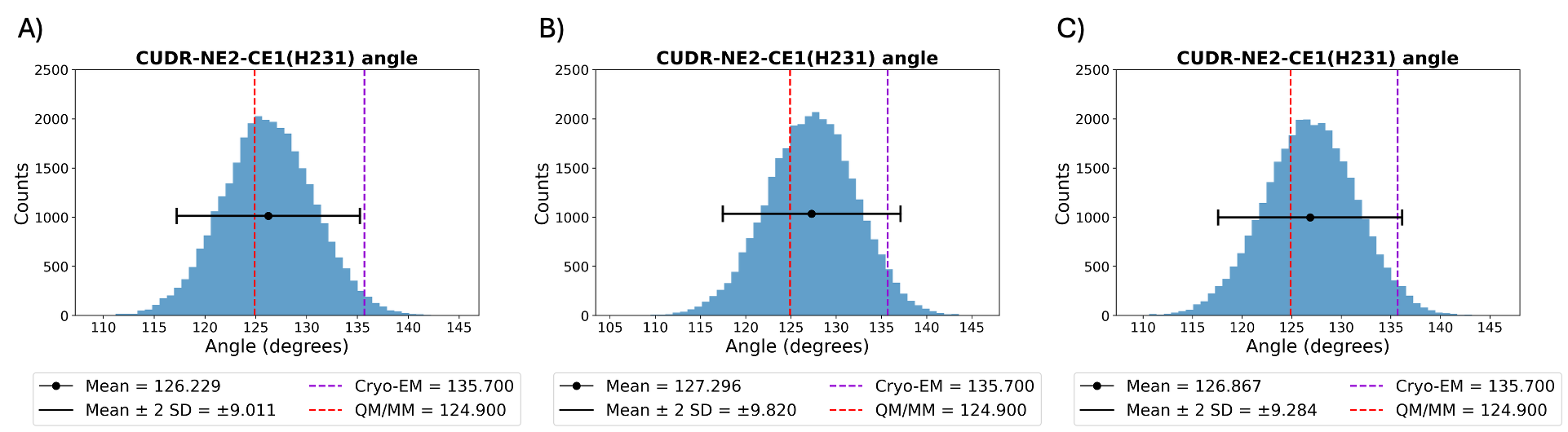

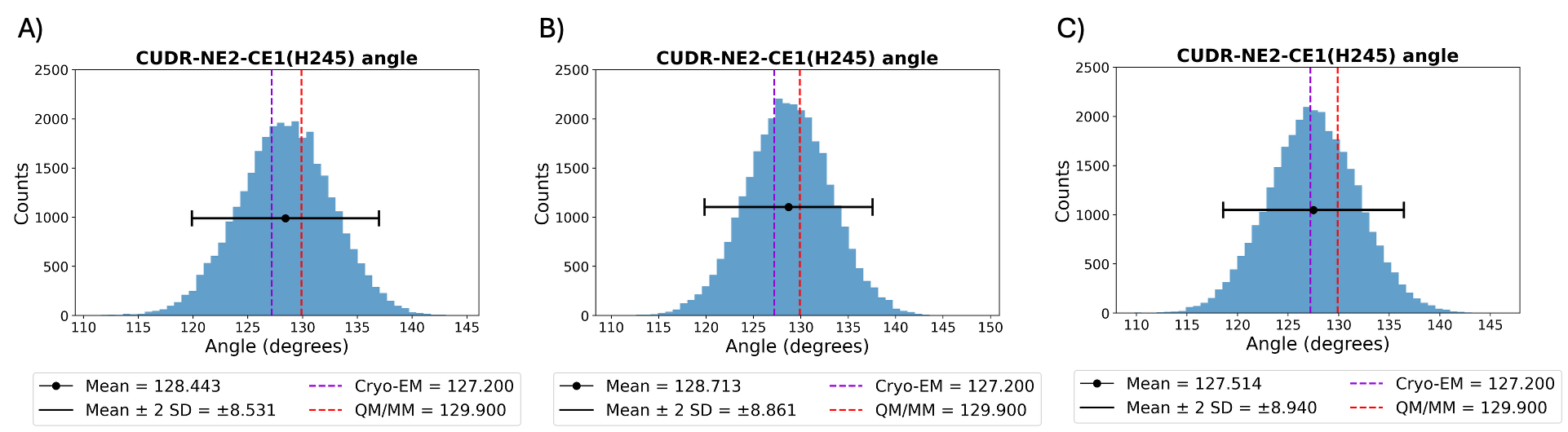

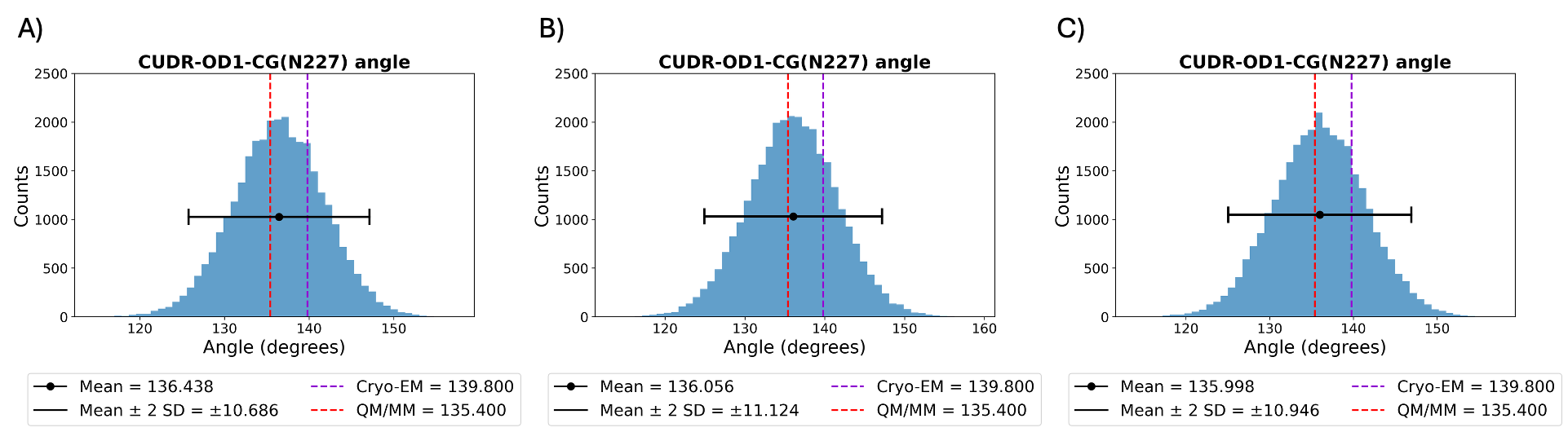

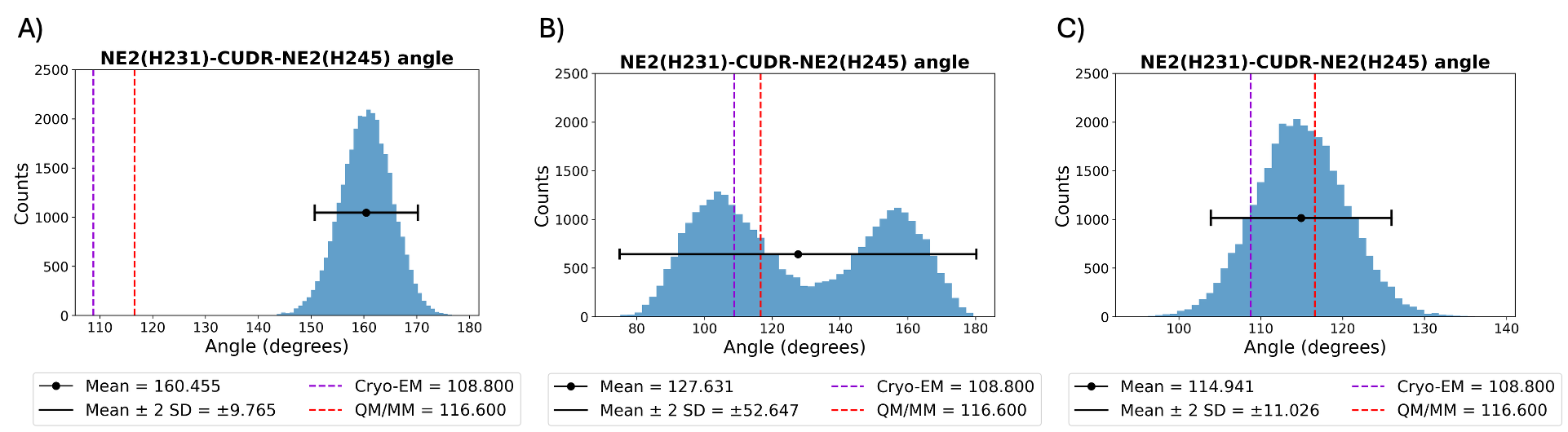

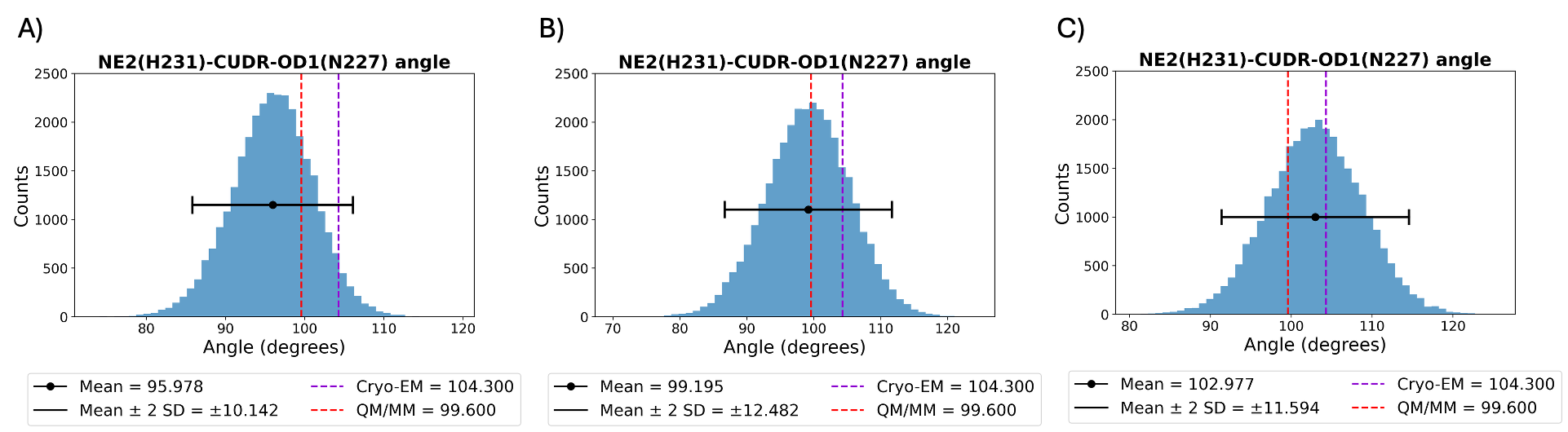

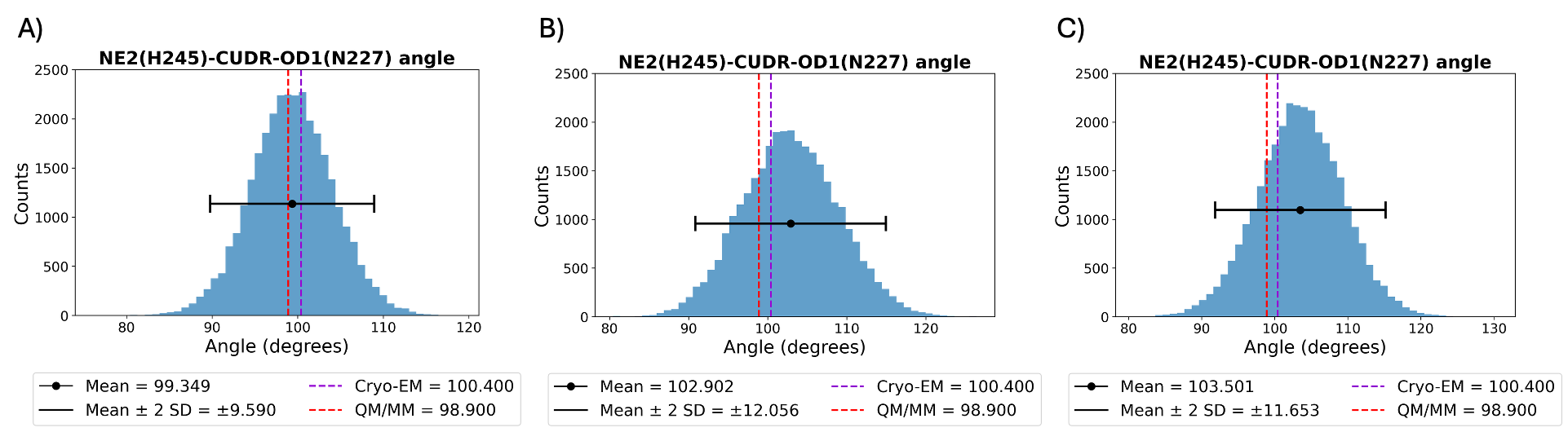

Figure S2. Parameter distributions sampled in simulations for the Cu_D_ site: A) Original parameter set derived from QM geometry; B) NE2(H231)-CUDR-NE2(H245) angle force constant turned off; C) NE2(H231)-CUDR-NE2(H245) angle equilibrium value set to QM/MM optimized value.

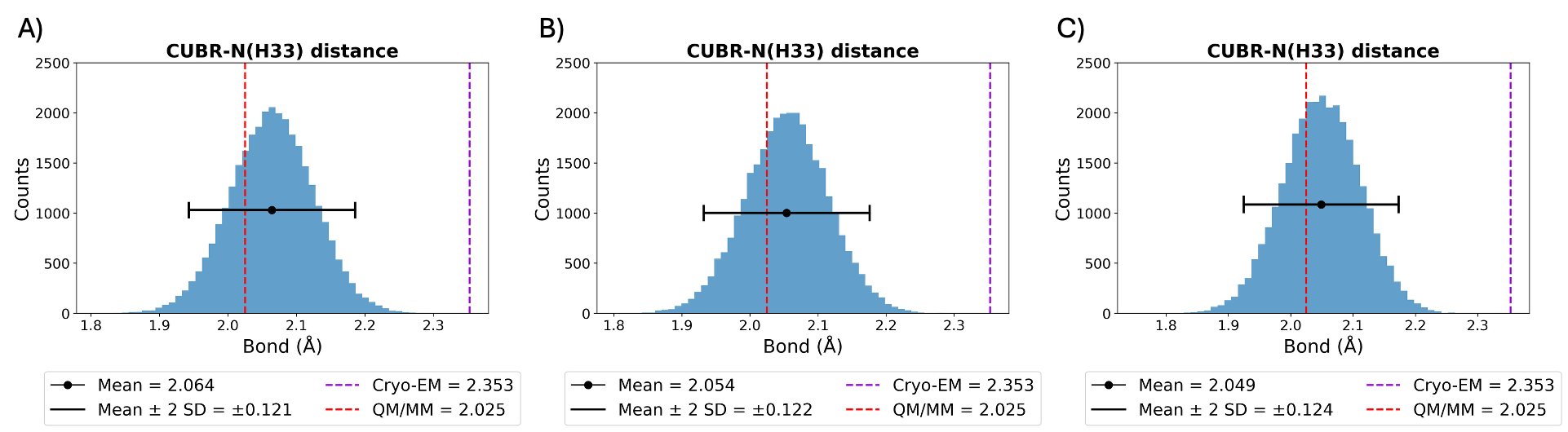

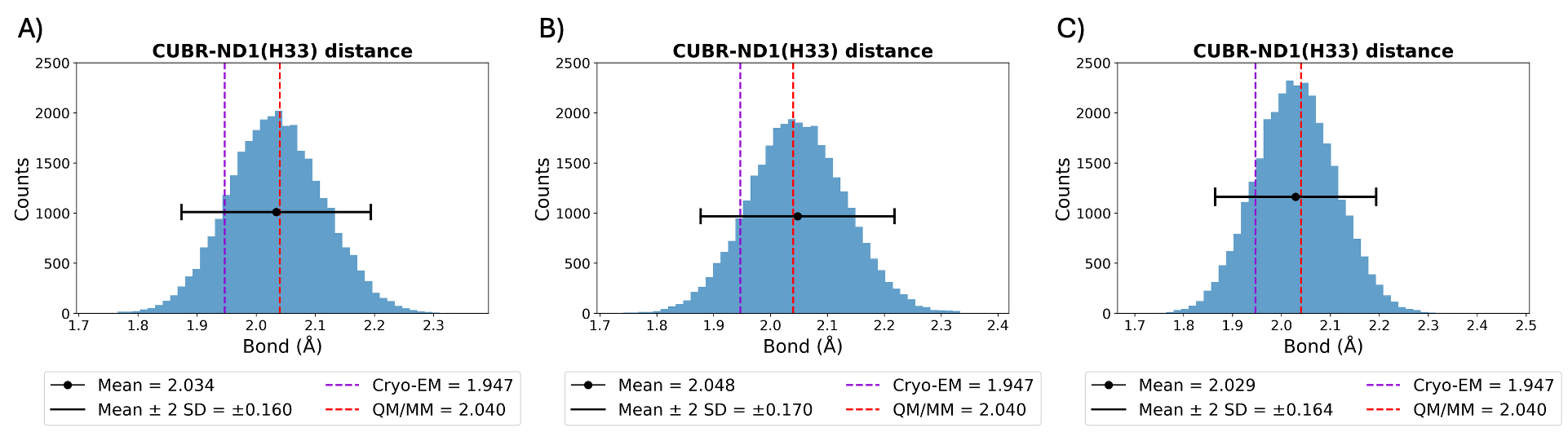

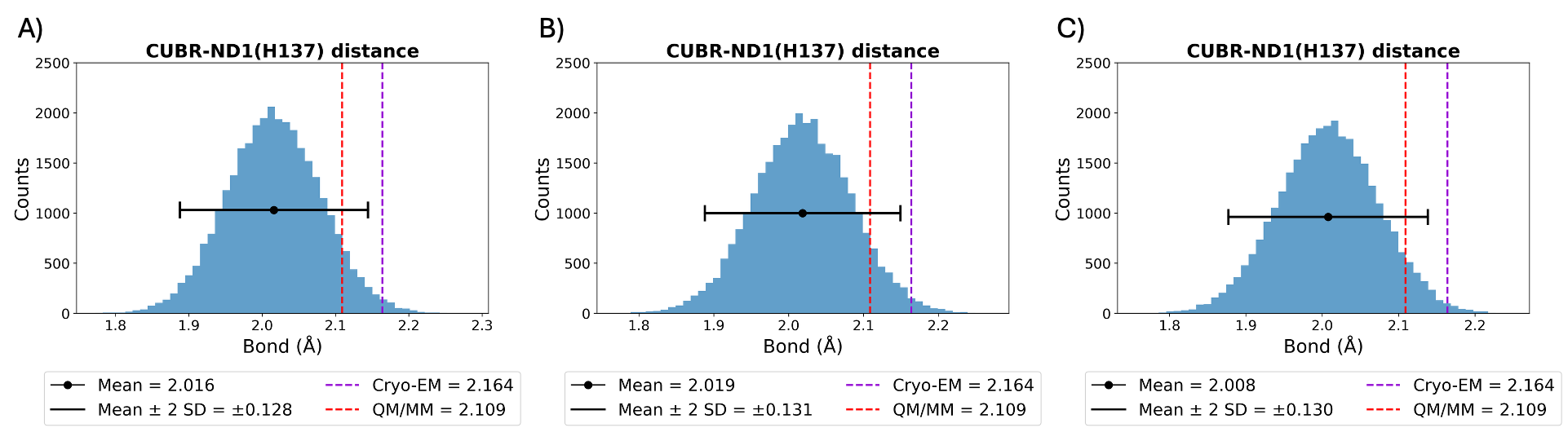

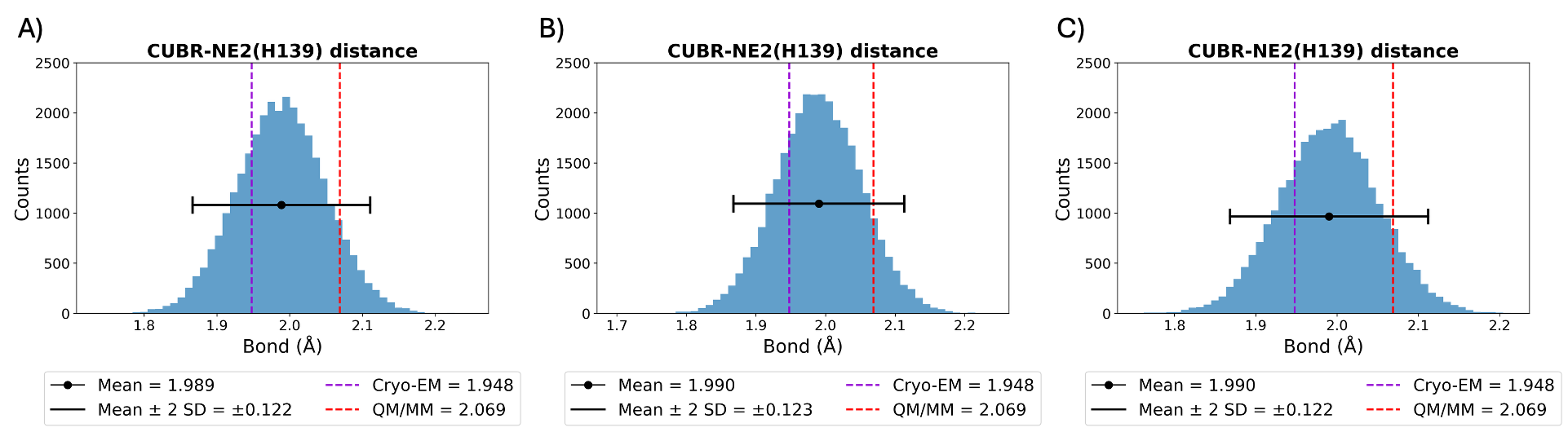

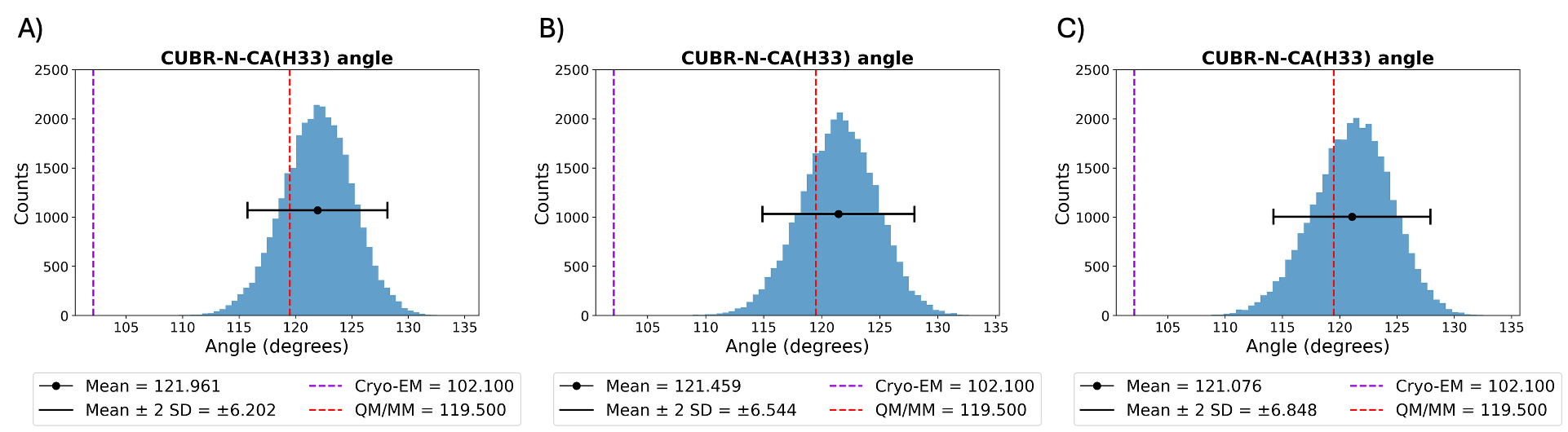

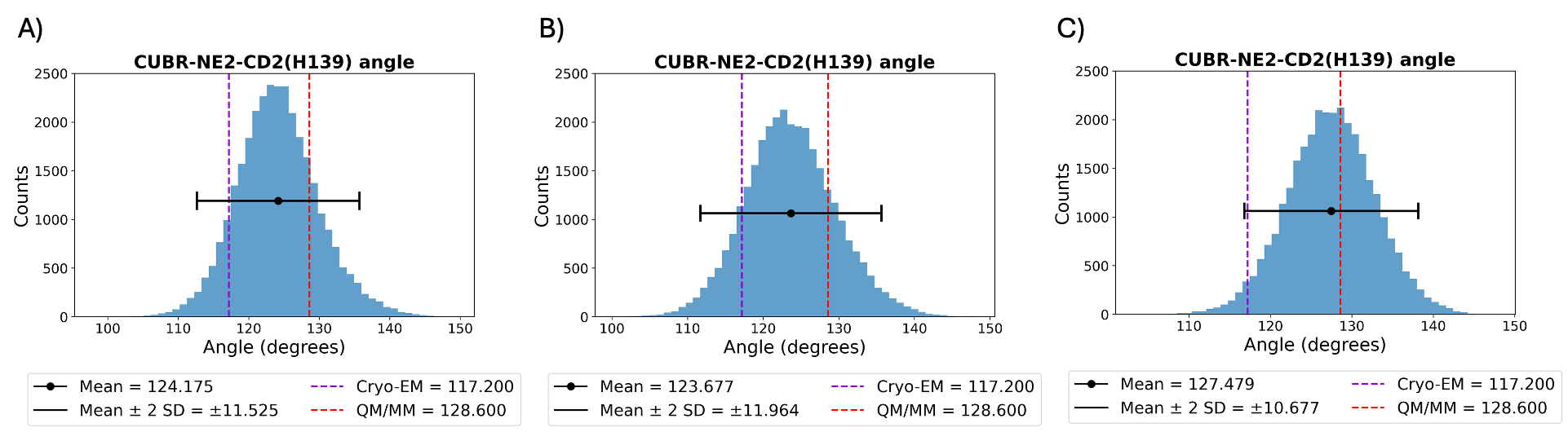

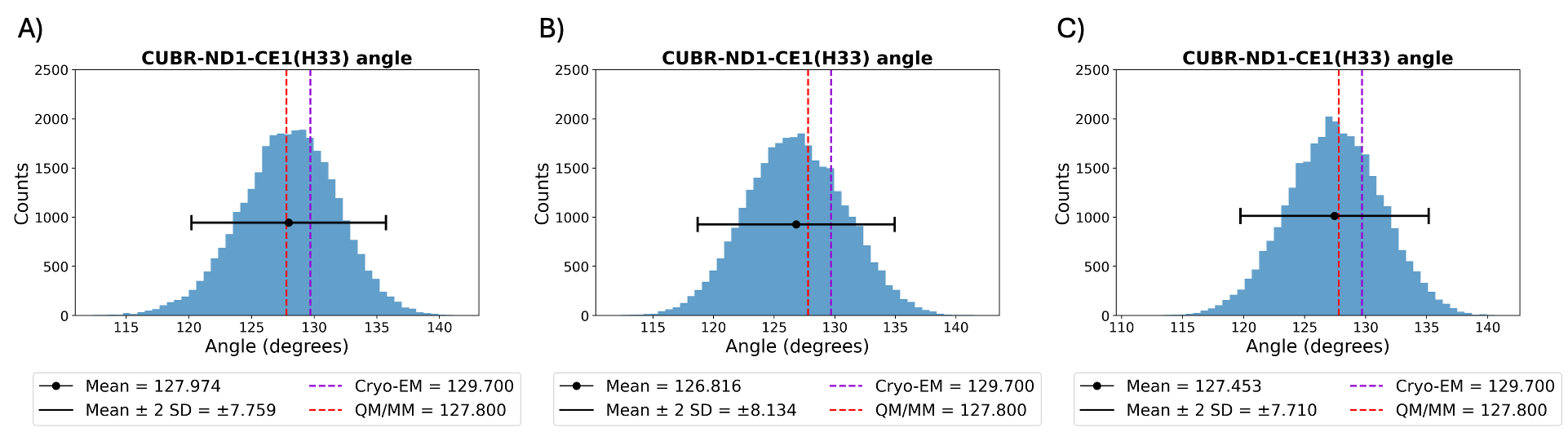

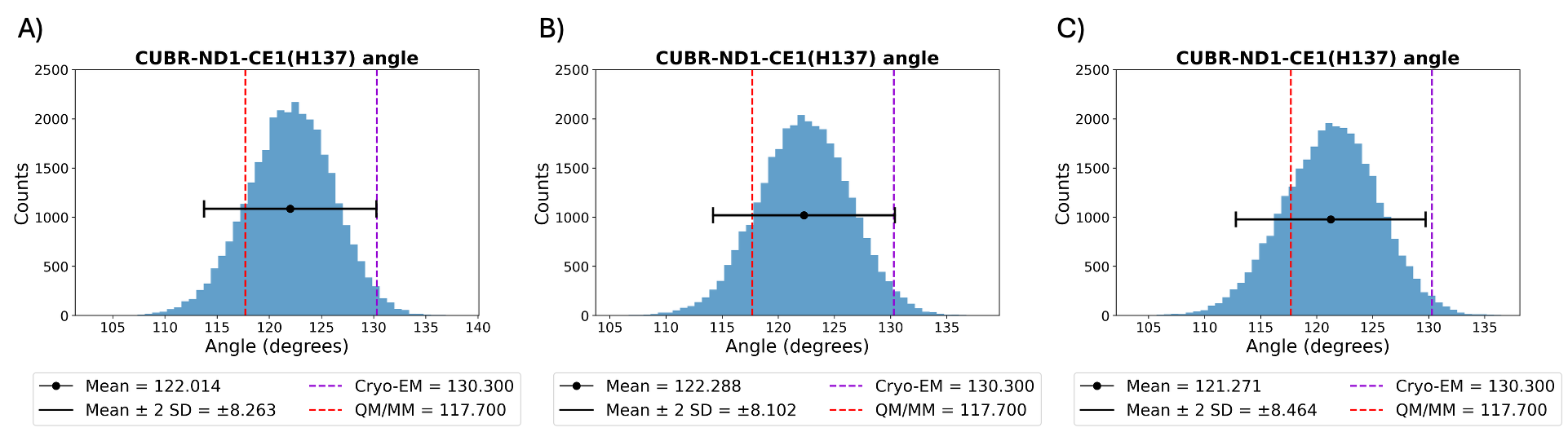

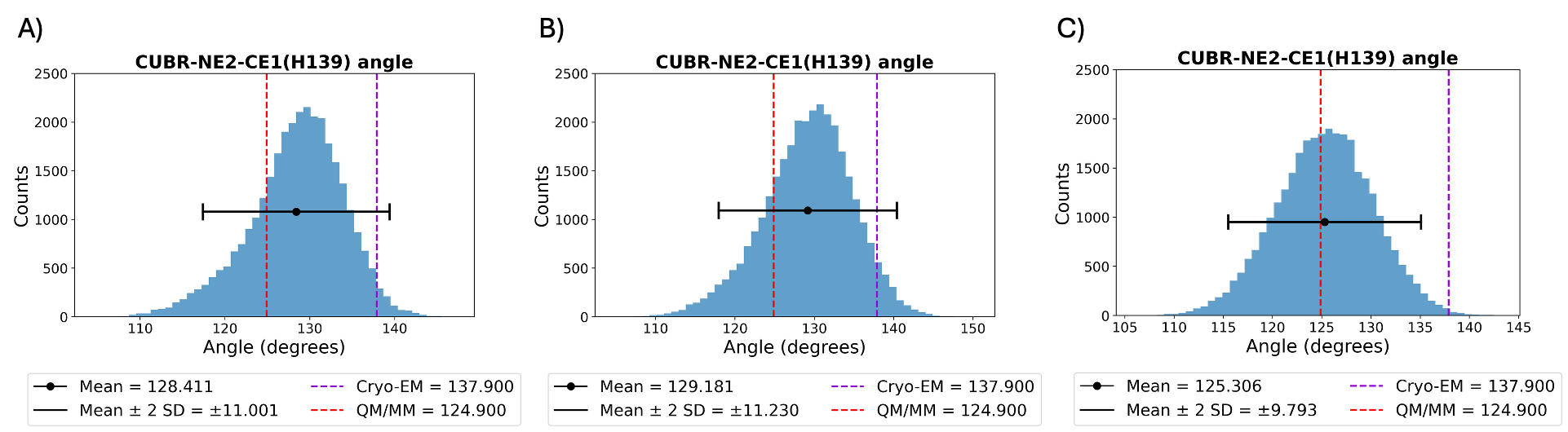

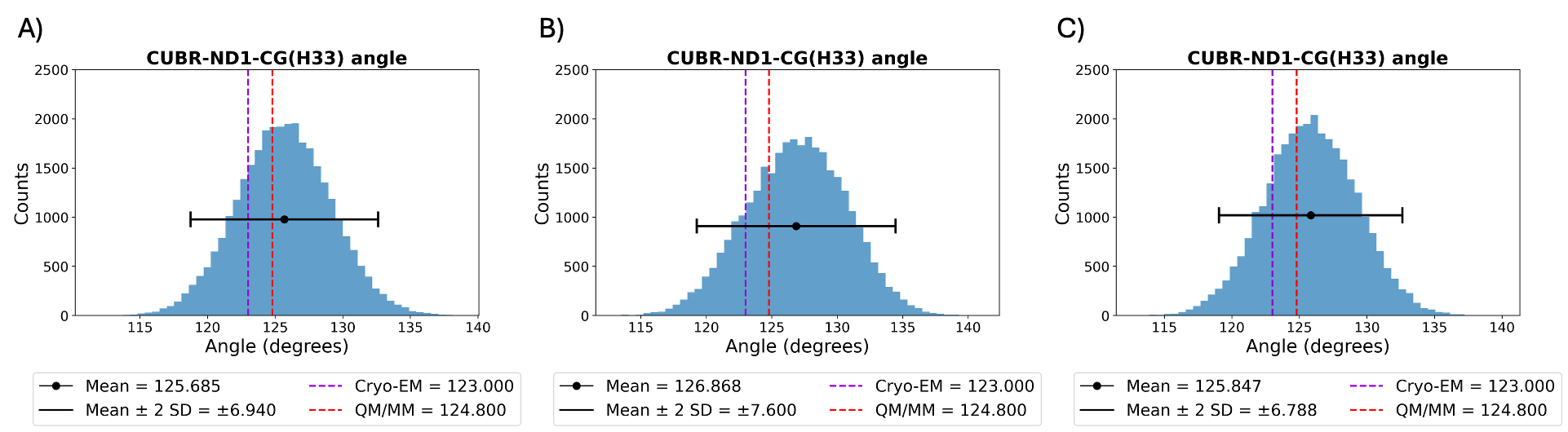

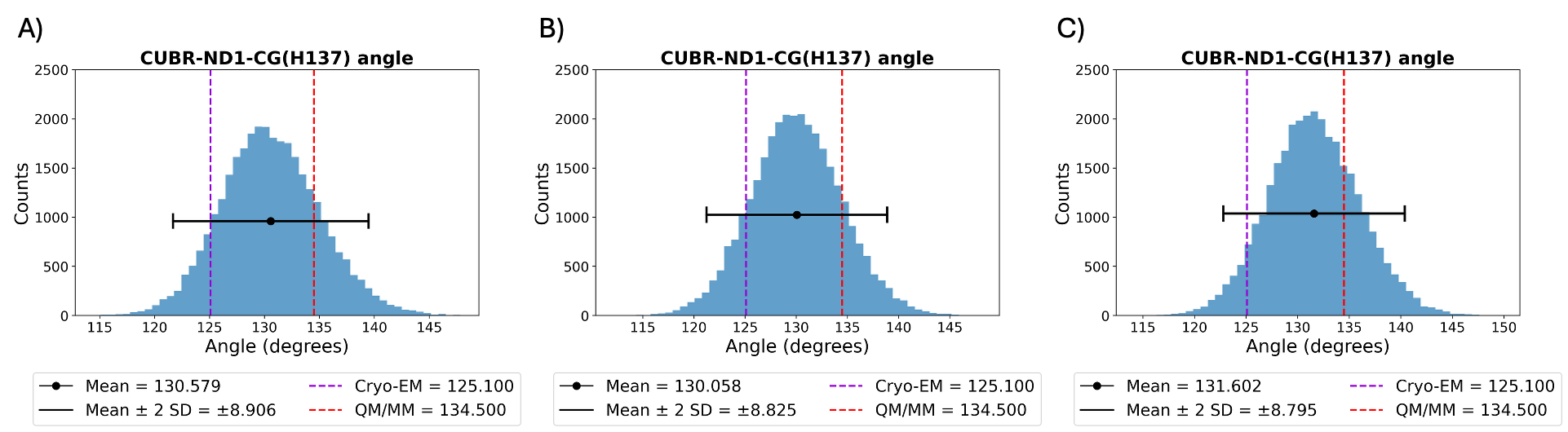

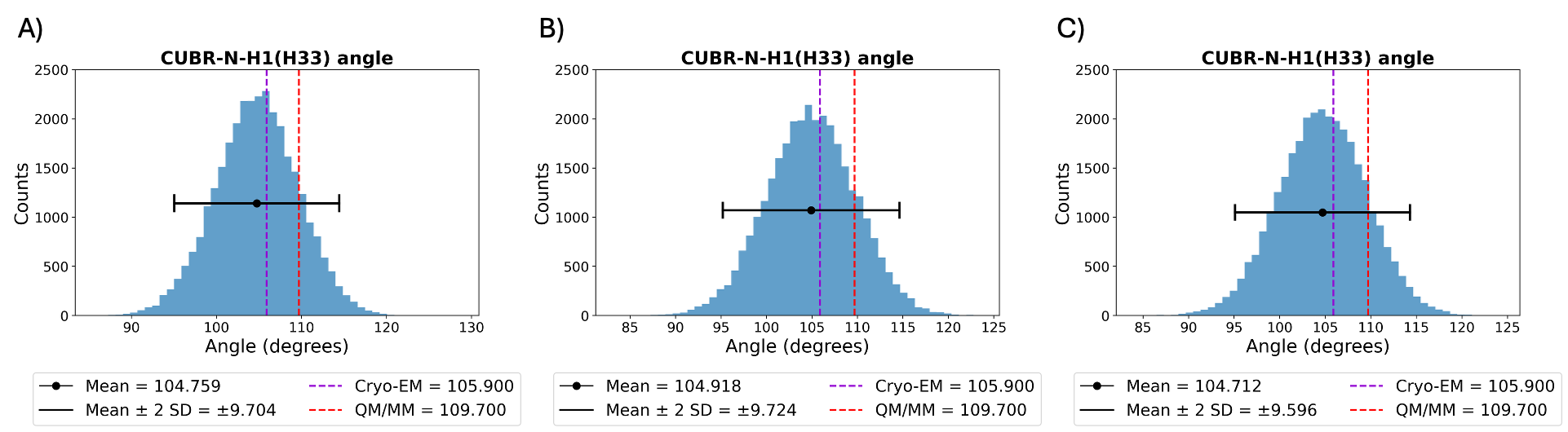

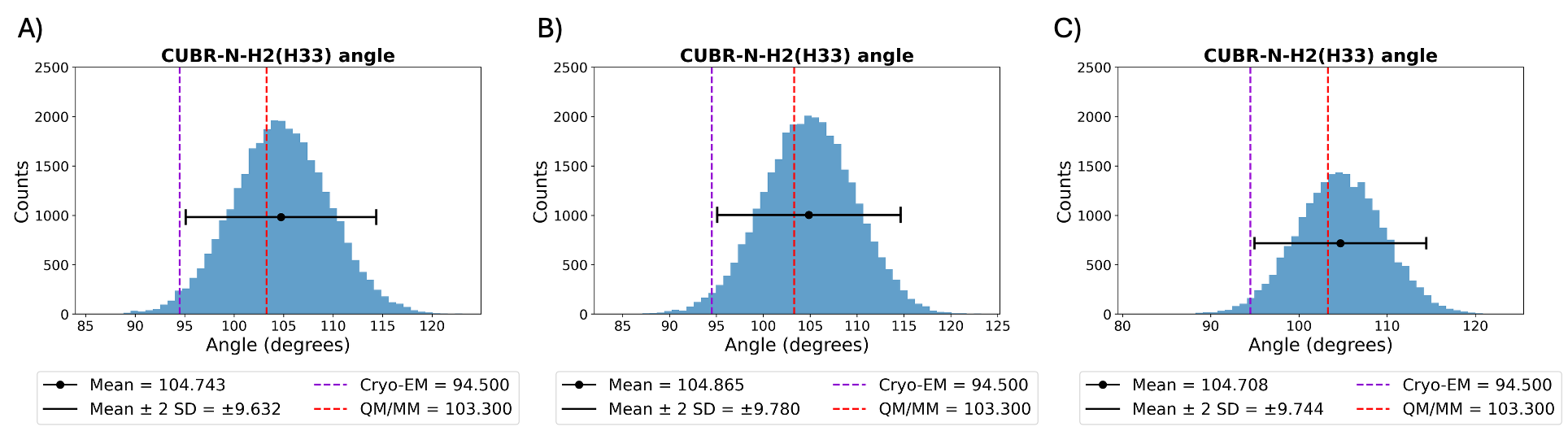

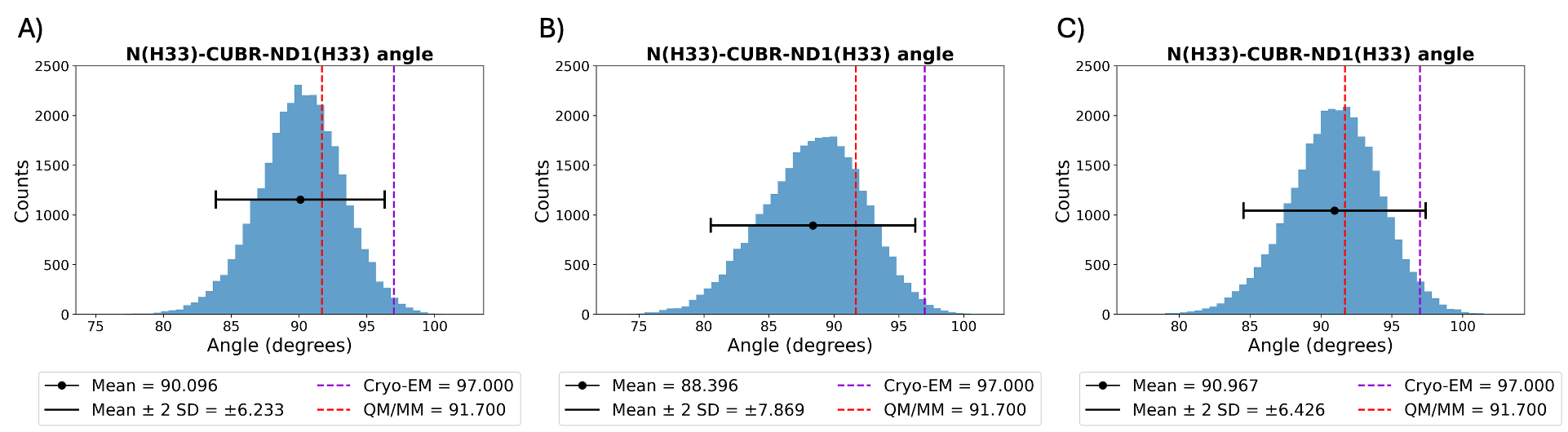

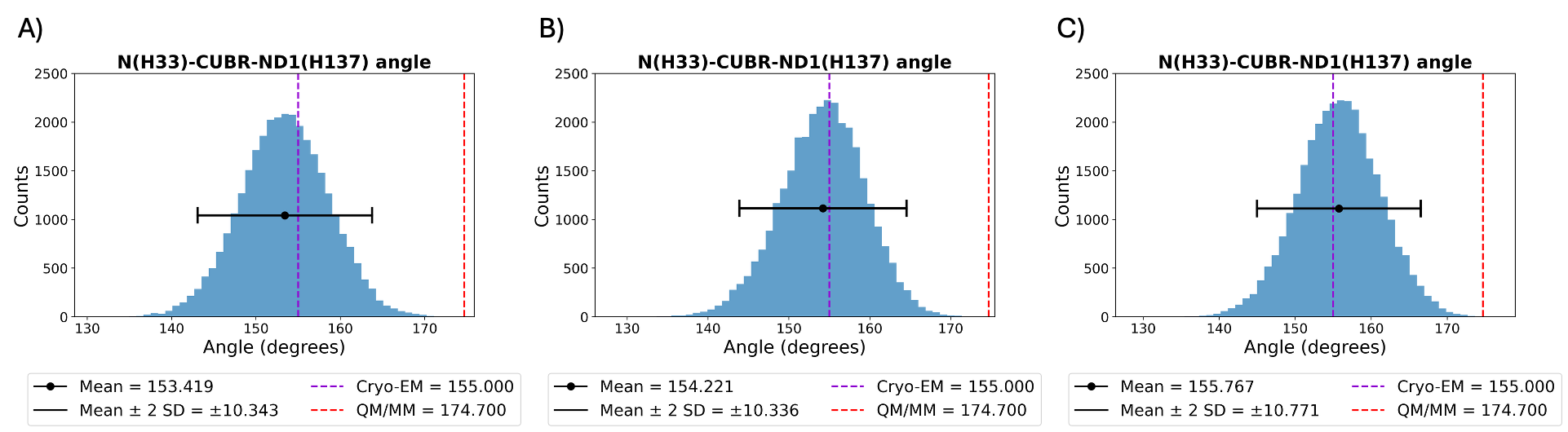

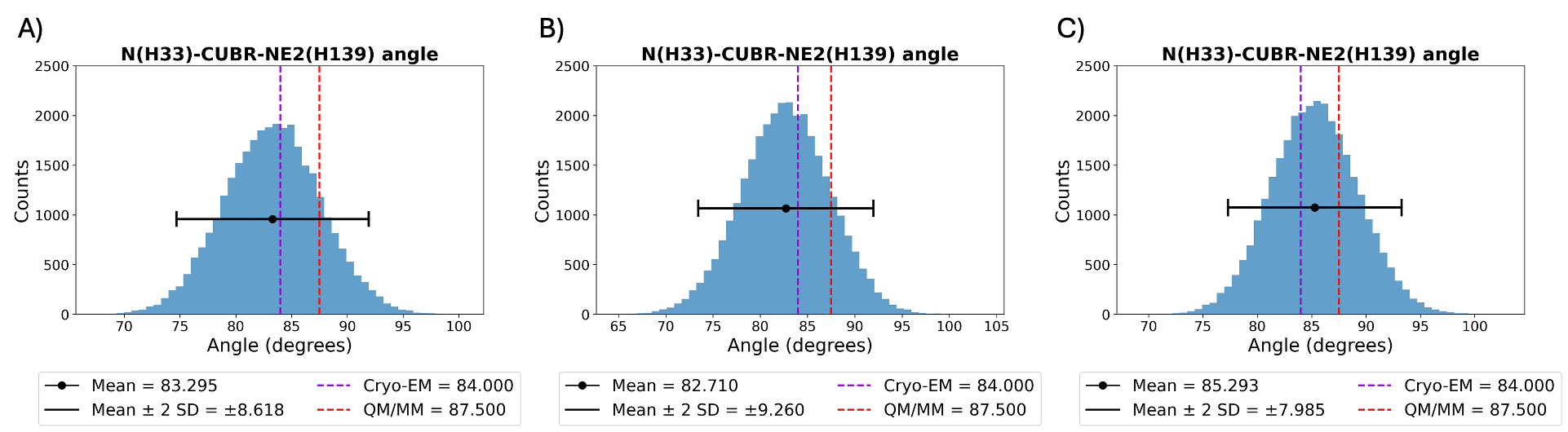

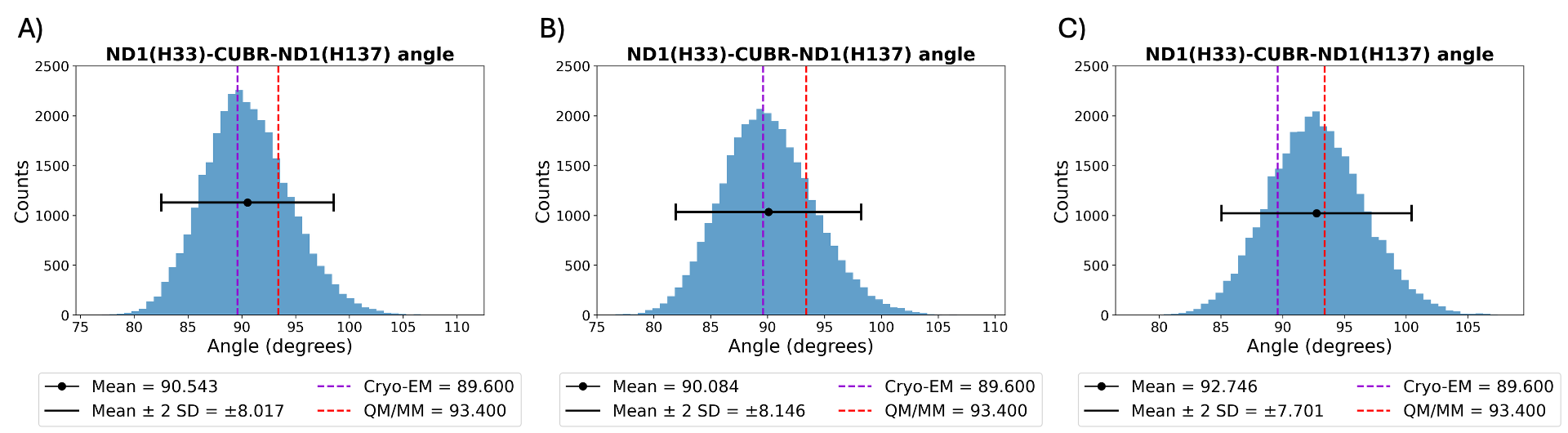

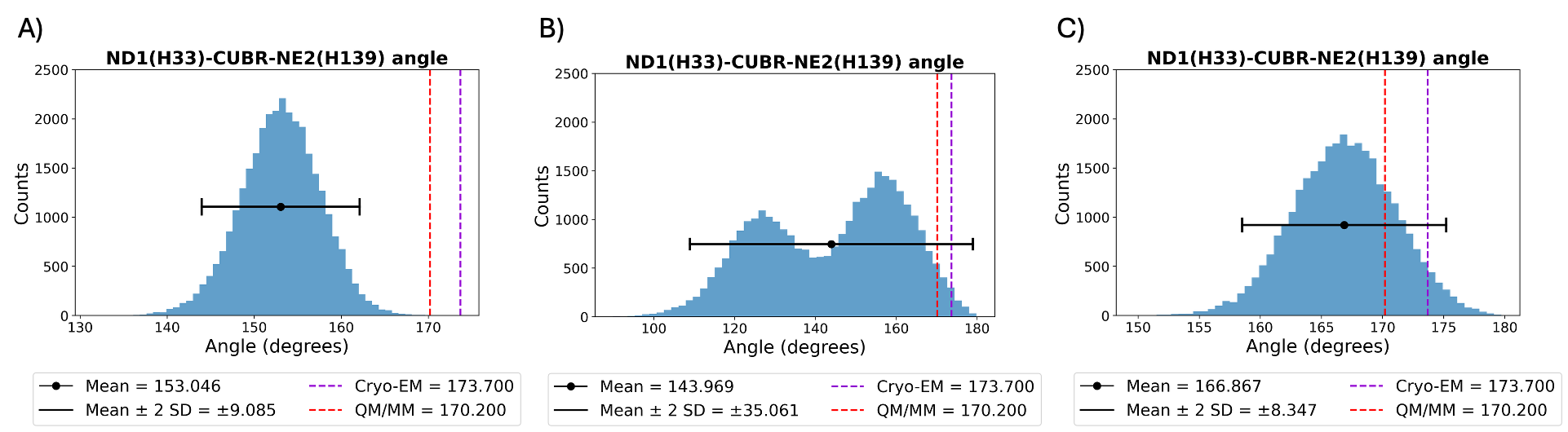

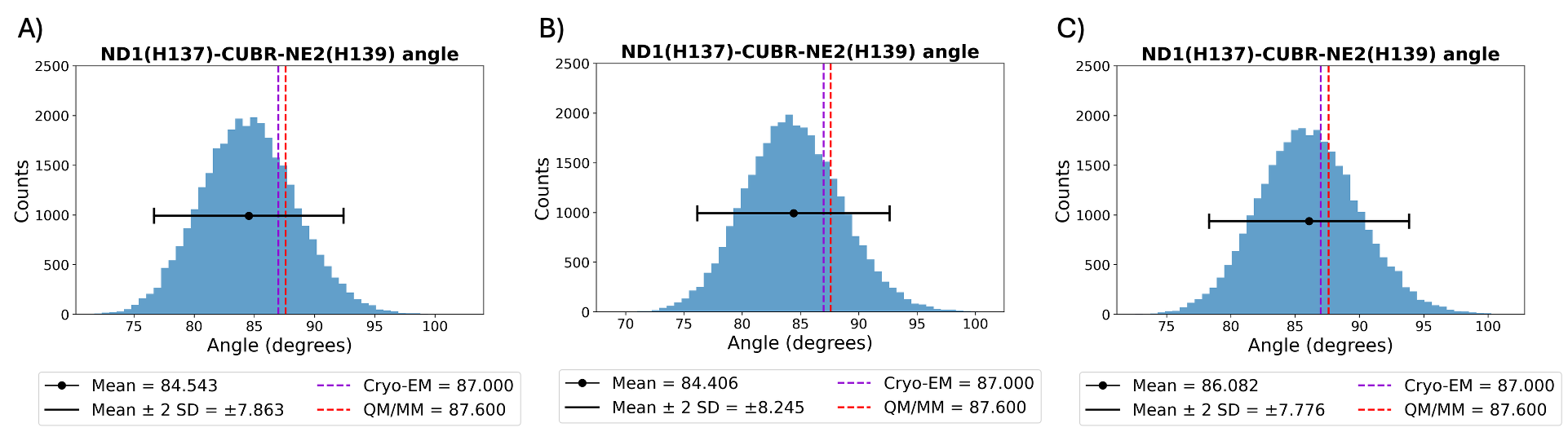

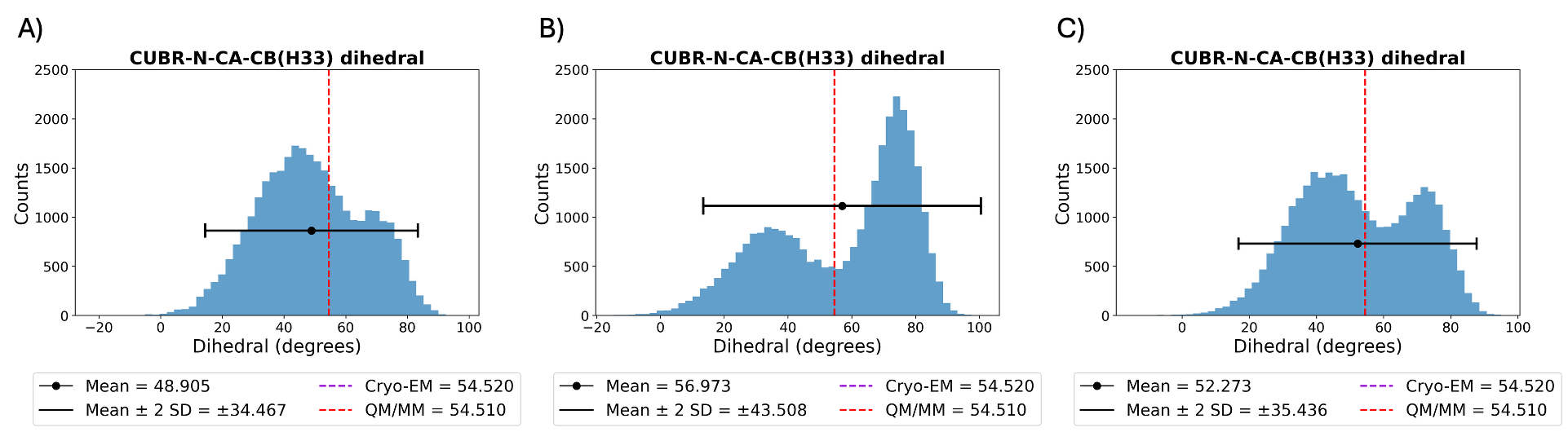

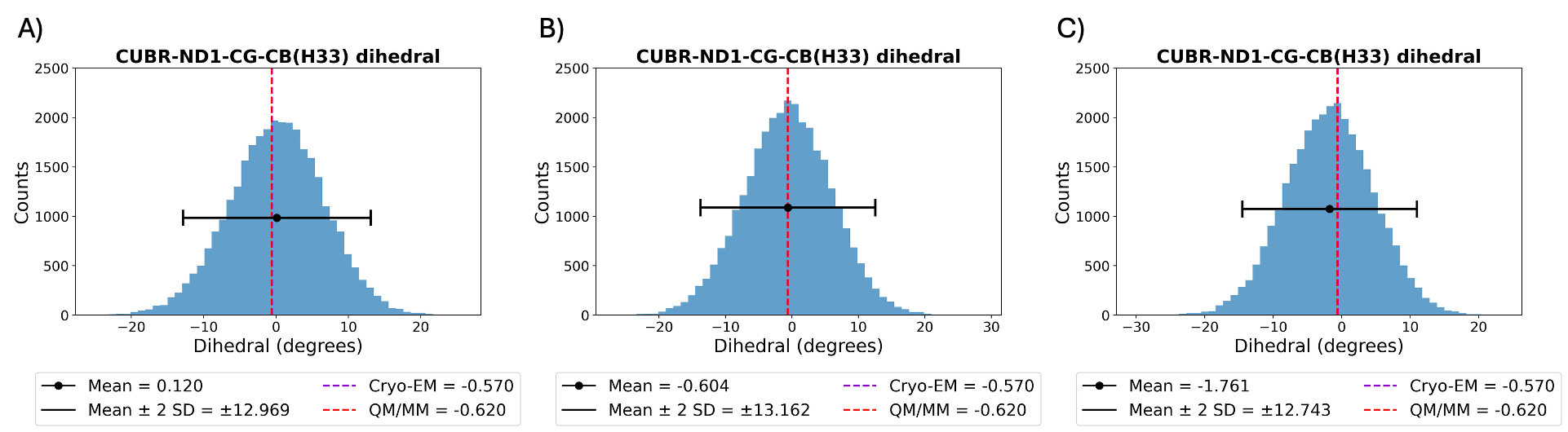

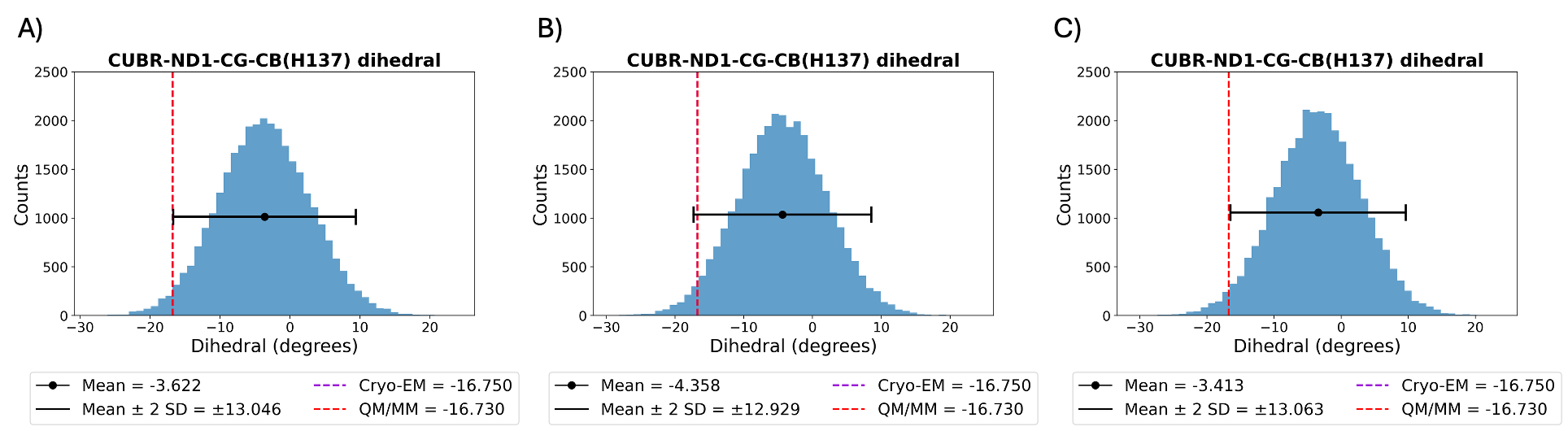

Figure S3. Parameter distributions sampled in simulations for the Cu_B_ site: A) Original parameter set derived from QM geometry; B) ND1(H33)-CUDR-NE2(H139) angle force constant turned off; C) ND1(H33)-CUDR-NE2(H139) angle equilibrium value set to QM/MM optimized value. Note that the dihedral QM/MM and cryo-EM values overlap so the purple dashed line is not visible.

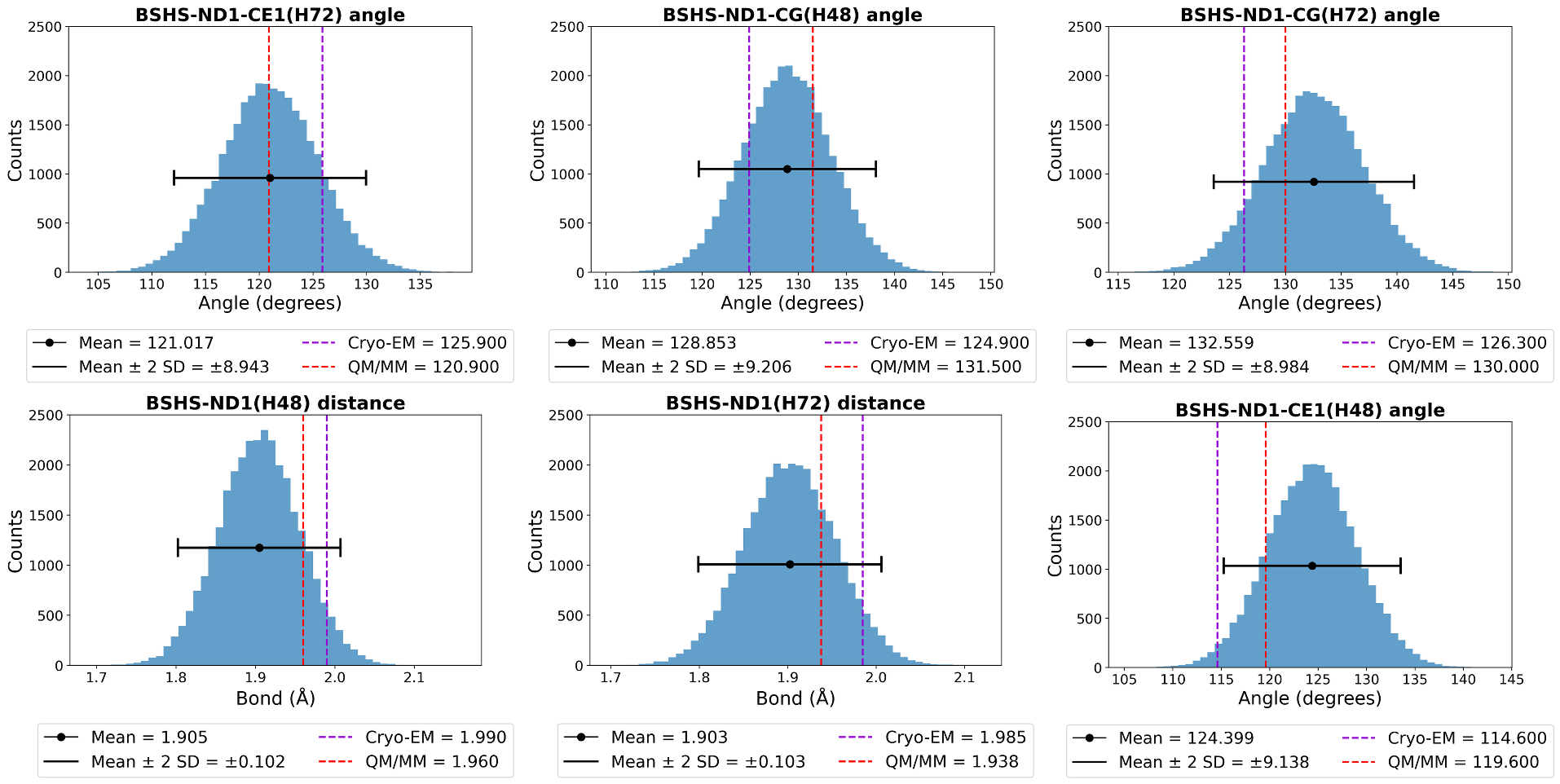

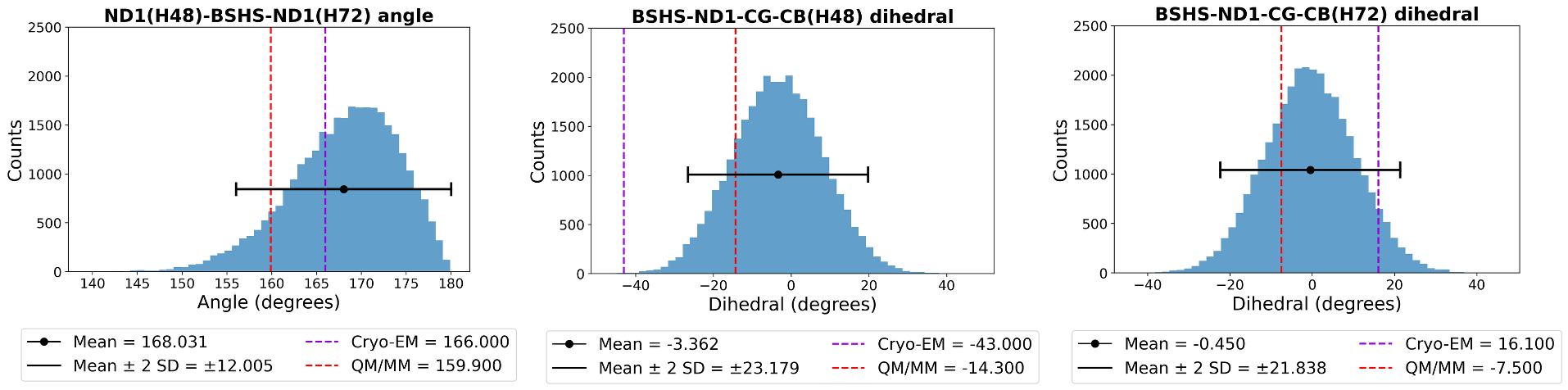

Figure S4. Parameter distributions sampled in simulations for the bis-His site.

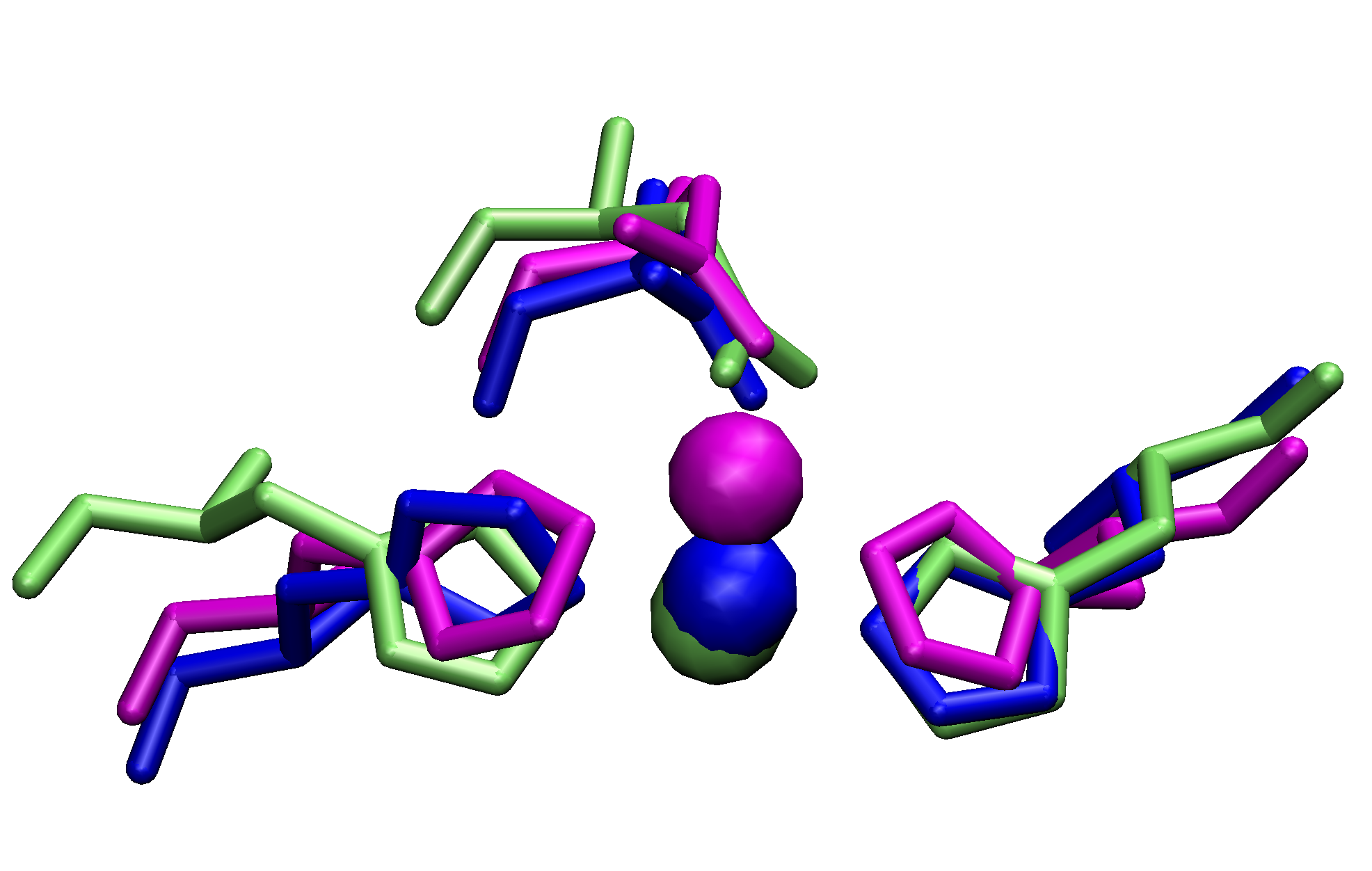

Figure S5. Structural overlay of cryo-EM representative geometry (frame from simulation optimized in QM/MM) in magenta, the first-shell preferred geometry (frame from simulation optimized in QM/MM) in blue, and the AMO cryo-EM geometry, which had dual Cu_C_ and Cu_D_ occupancy with lipid positioned between each metal site, in lime.

**System setup**

**Protonation states**

All Lys and Arg residues are positively charged.

The following Asp and Glu residues were protonated, remaining Asp and Glu residues are deprotonated: PmoA: Asp47, Asp 211, Glu100; PmoB: Asp382; PmoC: Asp166, Asp168, Glu69, Glu96, Glu100, Glu176, Glu237. The following protonation states for His residues were used: PmoA: Hse38, Hse40, Hse168, Hsd11, Hsp232; PmoB: Hse33, Hse48, Hse72, Hse137, Hse192, Hsd139, Hsd307; PmoC: Hsd134, Hsd160, Hsd173, Hsd231, Hsd245.

**Membrane composition:**

The following membrane composition was used: Upper leaflet: 63 DPPE, 96 POPE, 51 CDL, 42 POPG, 15 POPC, 27 DPPG; Lower leaflet: 66 DPPE, 93 POPE, 51 CDL, 42 POPG, 15 POPC, 27 DPPG.

**Lipids in the pore:**

Lipids in the pore were built using PACKMOL(1): (3 POPE in upper leaflet; 3 DPPE in lower leaflet; 3 CDL per leaflet (6 total inside pore).

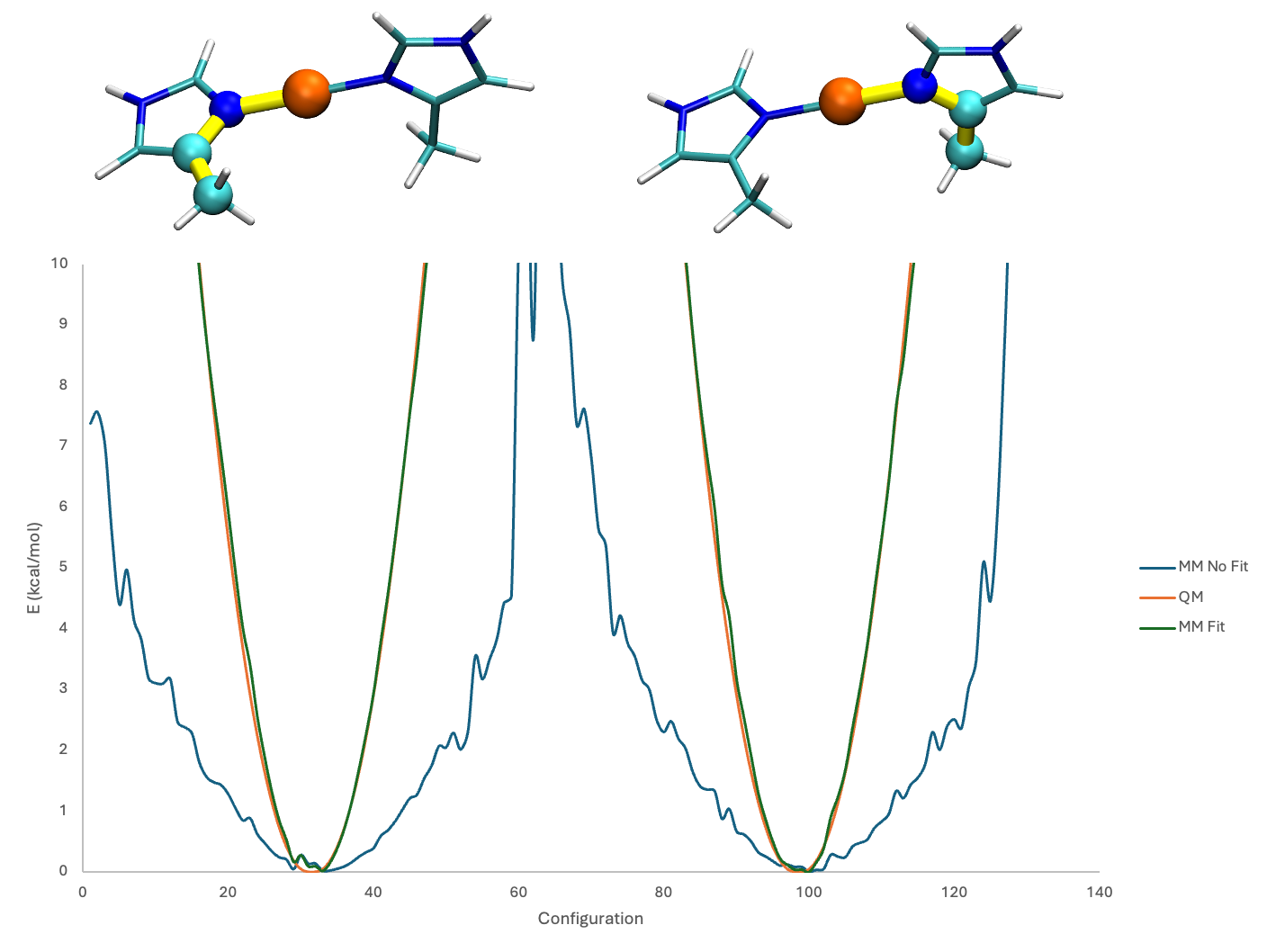

Figure S6. bis-His dihedral fit from FFTK. Dihedral configuration scanned shown in yellow.

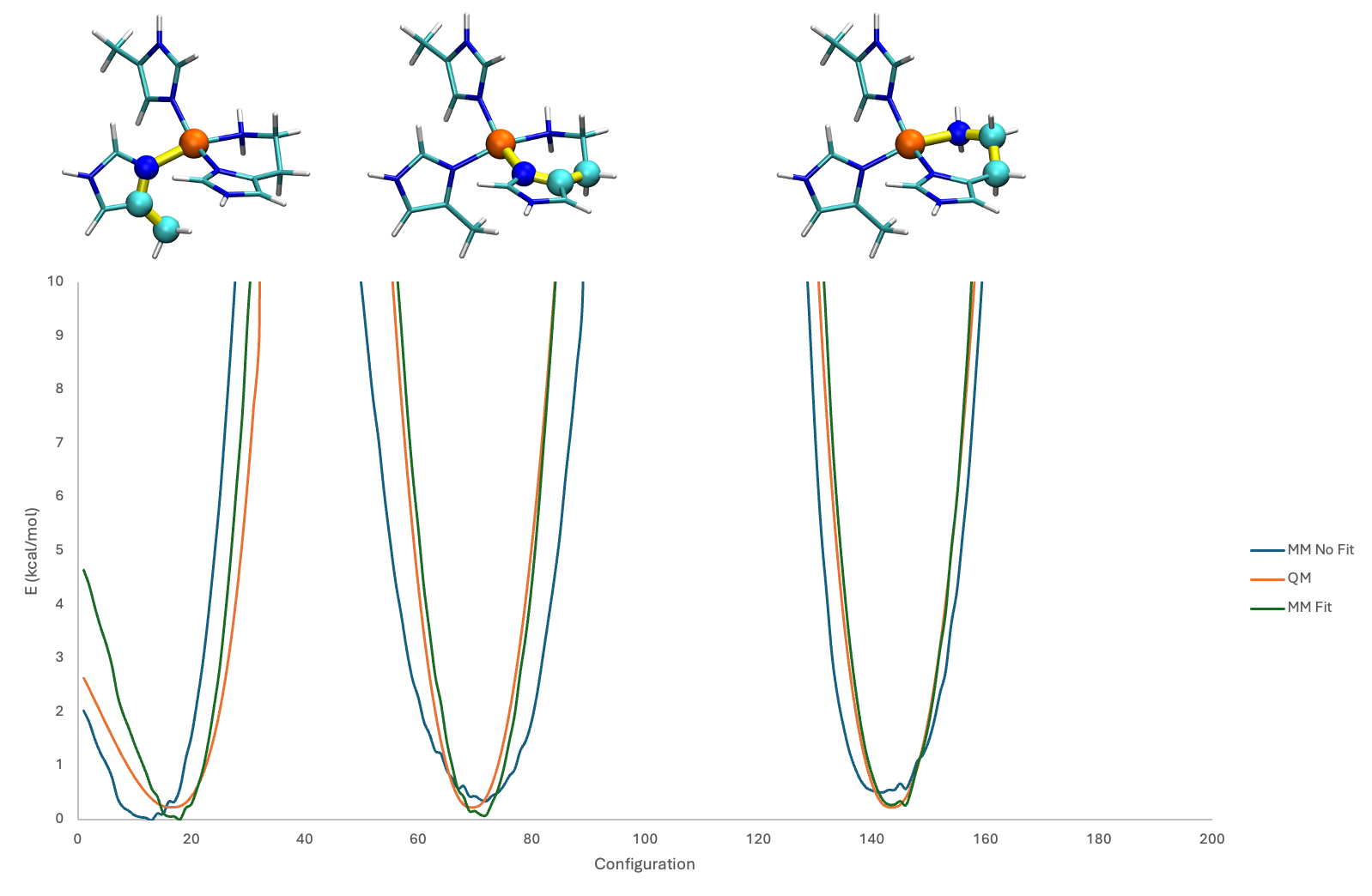

Figure S7. Cu_B_ dihedral fit from FFTK. Dihedral configuration scanned shown in yellow.

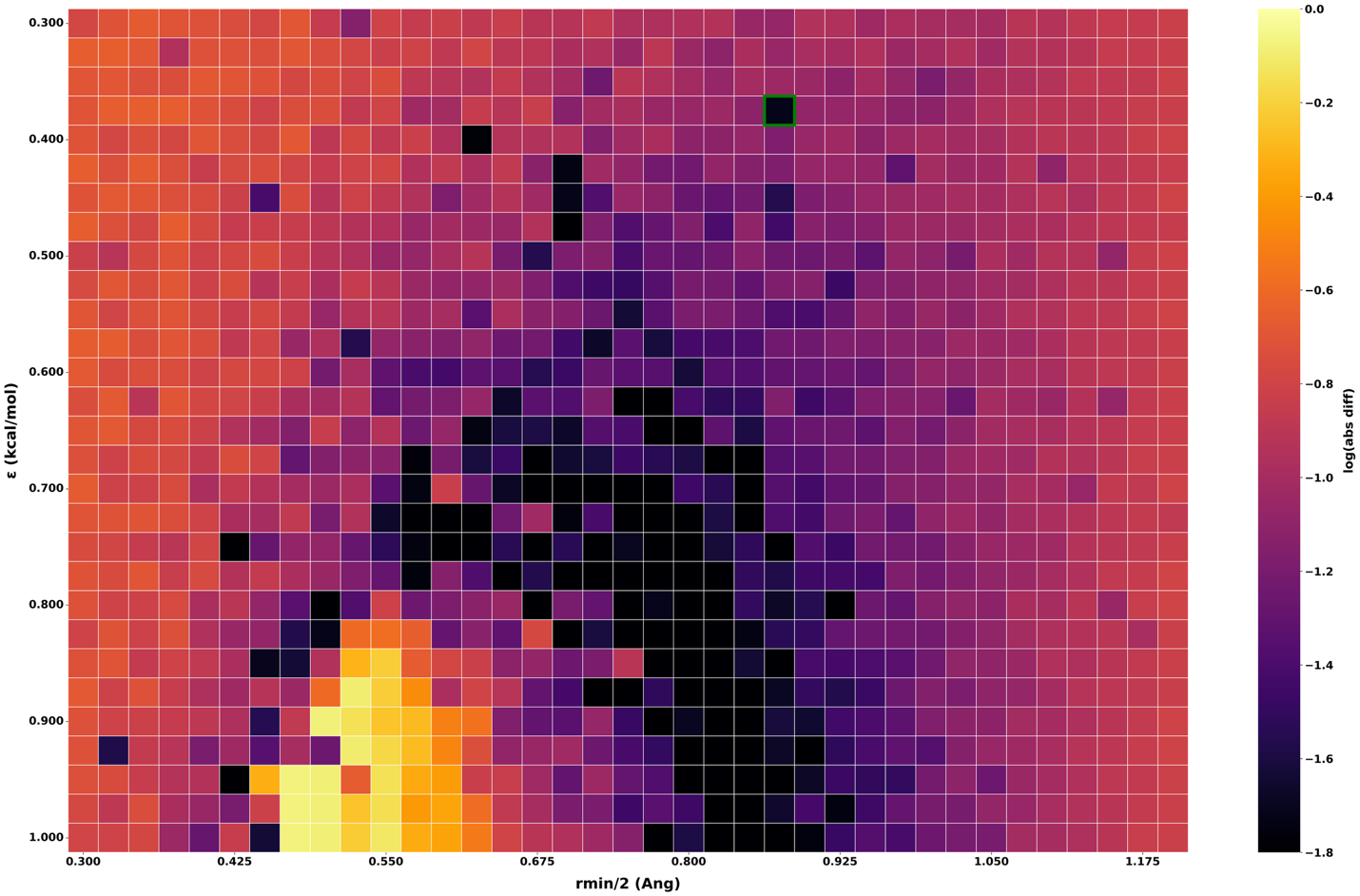

Figure S8. bis-His heatmap from Cu-water distance matching Lennard-Jones refinement. Values are plotted as the log of absolute difference of MM minimized Cu-water distance compared to QM/MM Cu-water distance. Highlighted in green is the chosen LJ parameter set.

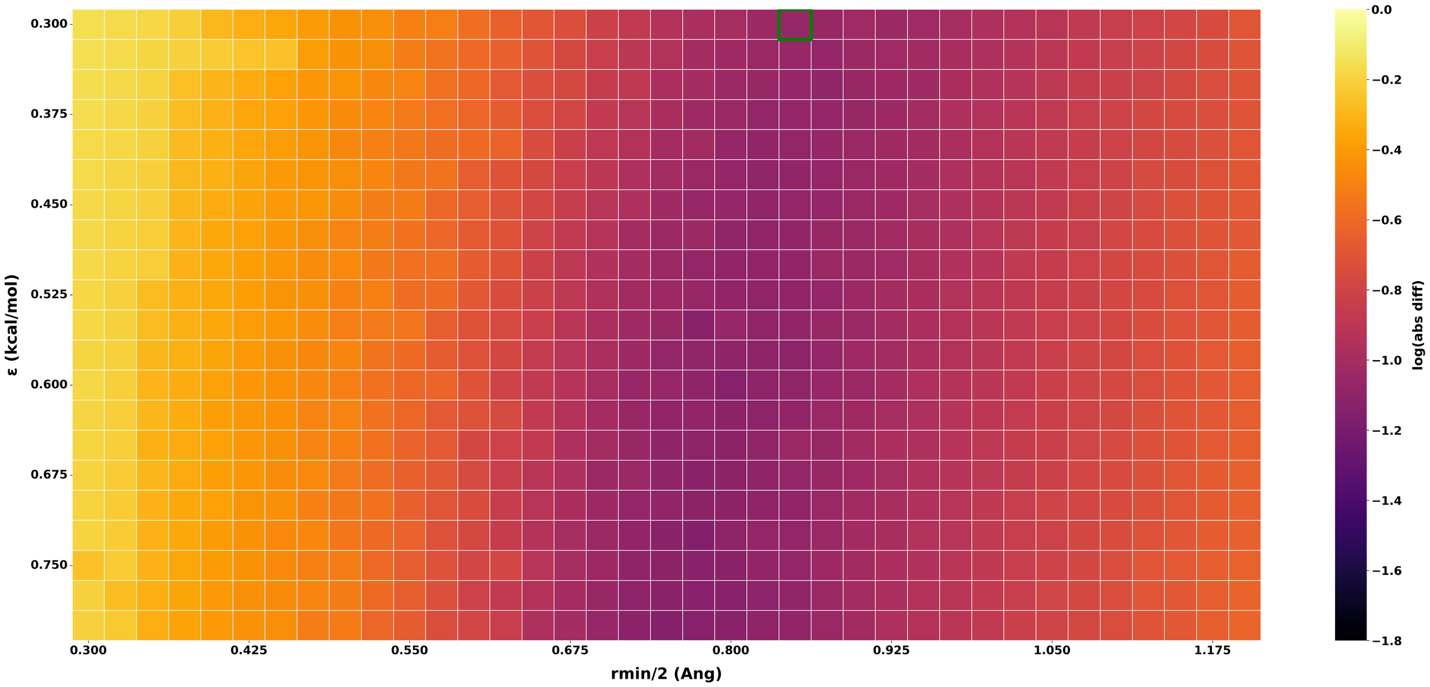

Figure S9. Cu_B_ heatmap from Cu-water distance matching Lennard-Jones refinement. Values are plotted as the log of absolute difference of MM minimized Cu-water distance compared to QM/MM Cu-water distance. Highlighted in green is the chosen LJ parameter set.

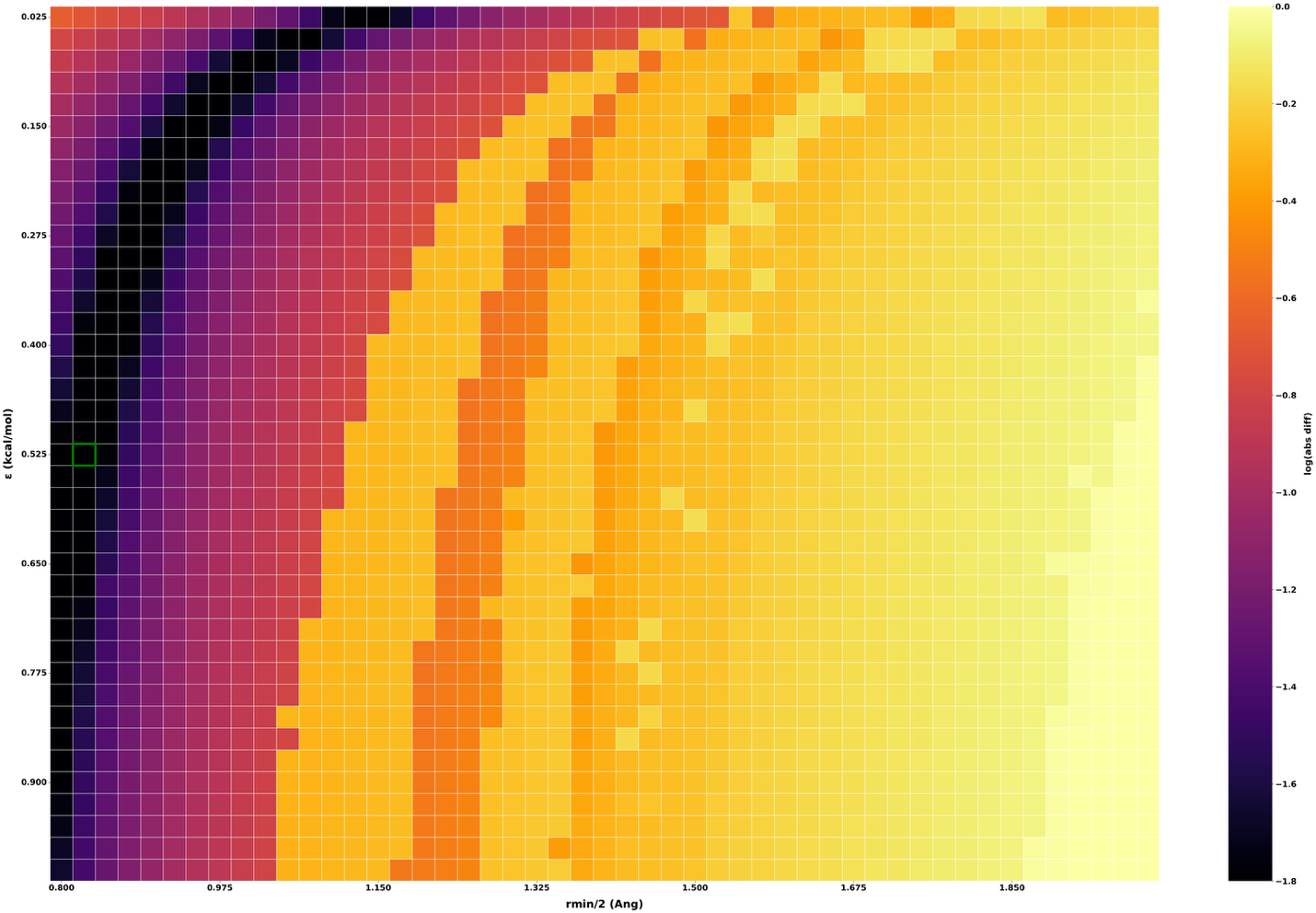

Figure S10. Cu_D_ heatmap from Cu-water distance matching Lennard-Jones refinement. Values are plotted as the log of absolute difference of MM minimized Cu-water distance compared to QM/MM Cu-water distance. Highlighted in green is the chosen LJ parameter set.

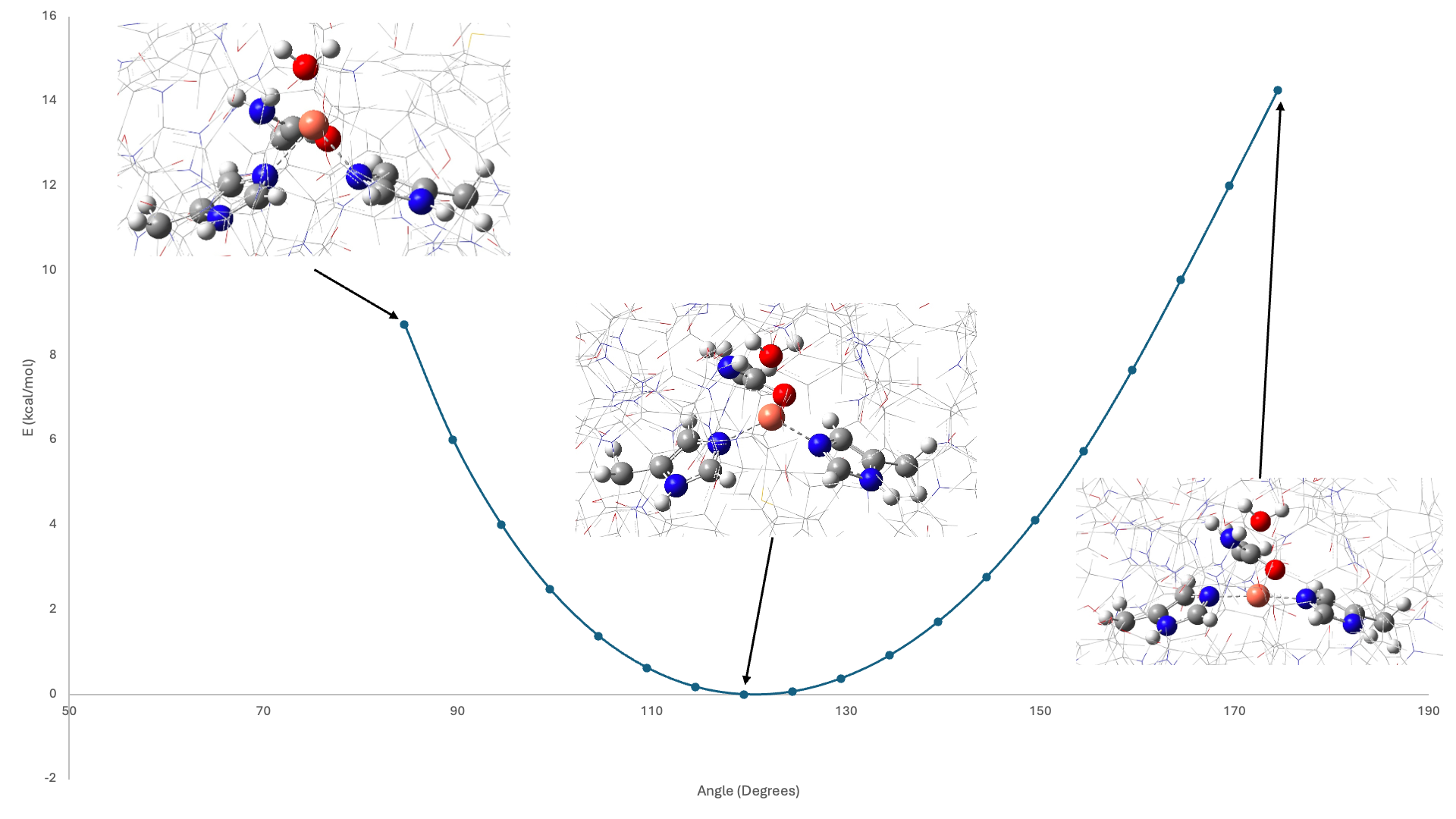

Figure S11. QM/MM scan of Cu_D_ site angle (NE2-CUDR-NE2) starting from cryo-EM representative geometry (~116 degrees) and scanning toward first-shell preferred geometry (~163 degrees).

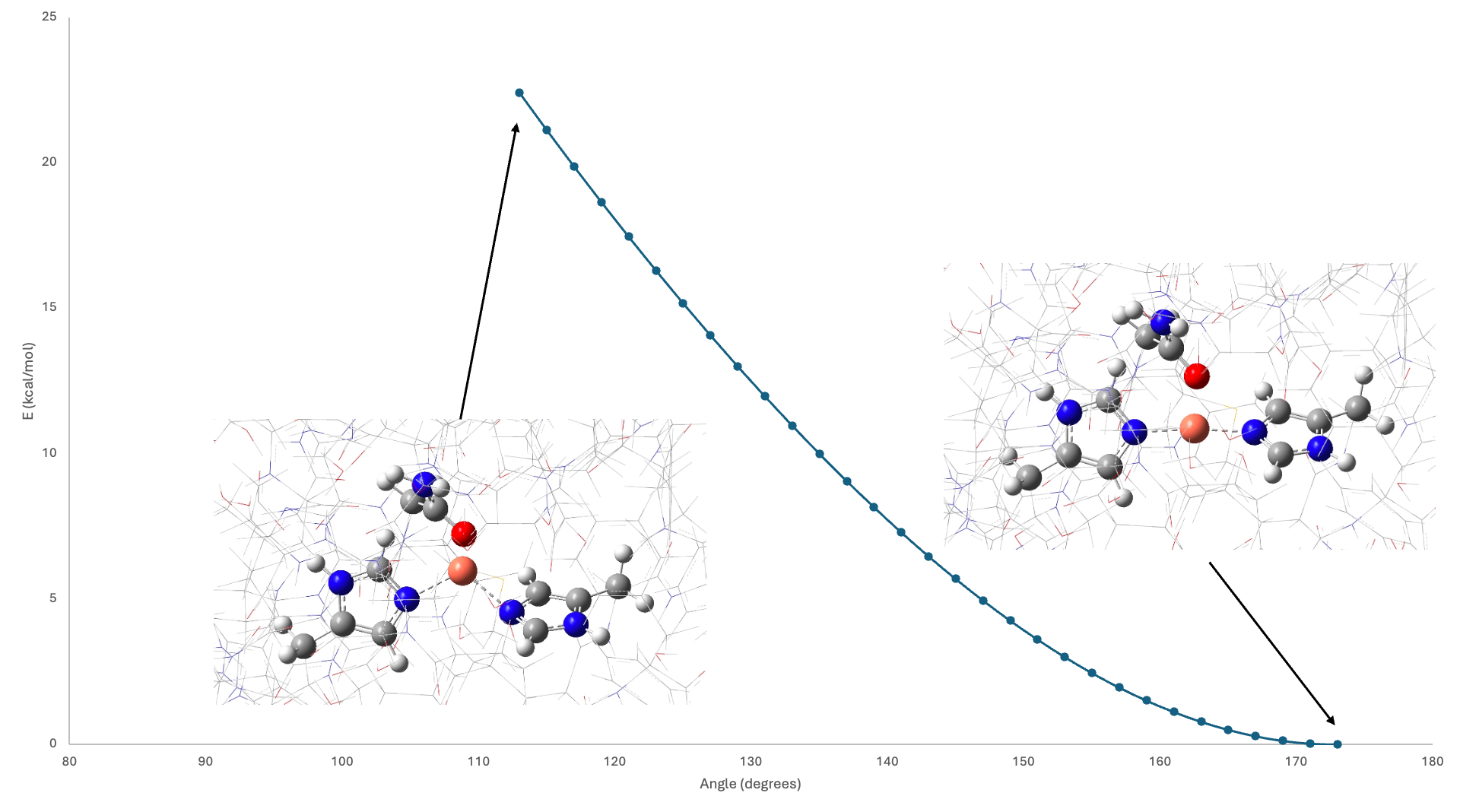

Figure S12. QM/MM scan of Cu_D_ site angle (NE2-CUDR-NE2) starting from the first-shell preferred geometry (~163 degrees) and scanning towards cryo-EM geometry (~116 degrees).

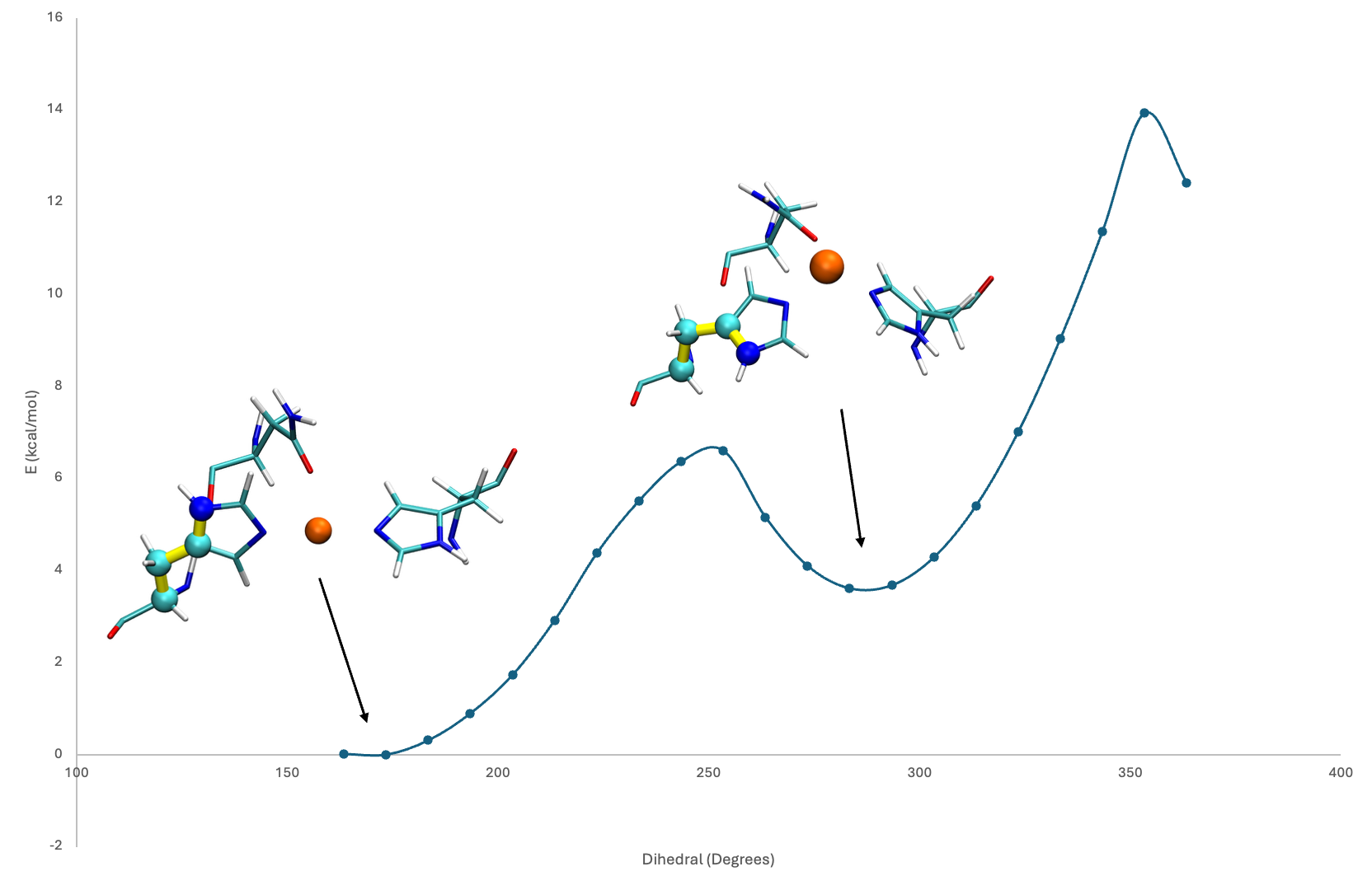

Figure S13. QM/MM scan of the Cu_D_ site dihedral (H231:CA-CB-CG-ND1) showing coupling to the NE2-CUDR-NE2 angle. The scan starts from the first-shell preferred geometry (left) in which the dihedral and angle are 173 and 155 degrees, respectively, and scans the dihedral toward the cryo-EM geometry of 283 degrees (right), inducing the angle to also change to a more cryo-like 127 degrees. The increased stability of the first-shell preferred geometry in this scan originates in the MM region.
